# Durable human CD8^+^ T cell memory emerges from distinct differentiation trajectories

**DOI:** 10.64898/2026.12.17.774925

**Authors:** Sarah Adamo, Christoph Schultheiß, Huaitao Cheng, Curtis Cai, Yu Gao, Akhirunnesa Mily, Sian Llewellyn-Lacey, David Wullimann, Anne Eugster, Brenda Besemer, Samantha J. Buss, Mascha Binder, Soo Aleman, David A. Price, Hans-Gustaf Ljunggren, Marcus Buggert

## Abstract

Long-term CD8⁺ T cell memory is generally associated with restrained differentiation, whereas progressive effector differentiation is thought to constrain memory potential. Whether durable human memory requires convergence on a common differentiation path remains unclear. To address this question, we longitudinally tracked 44 epitope-specific CD8⁺ T cell populations throughout the primary response to yellow fever vaccination and into memory. Early differentiation varied systematically by epitope specificity. Activated, more differentiated populations underwent greater expansion and contraction, whereas resting, less differentiated populations contracted less and became relatively enriched over time. More differentiated responses displayed enhanced mTORC1 signaling, consistent with stronger TCR-driven activation. Among HLA-A*02:01-restricted responses, stronger predicted peptide–HLA binding was associated with greater early activation. Phenotypic differences narrowed over subsequent months but did not fully resolve. In individuals vaccinated more than a decade earlier, responses corresponding to both differentiation trajectories remained readily detectable and phenotypically distinct, despite comparable levels of TCF1 expression. Together, these findings indicate that durable human CD8⁺ T cell memory is not confined to a single stem-like state but instead encompasses distinct epitope-associated phenotypes linked to divergent early differentiation trajectories.

## Introduction

Durable immunological memory is central to long-term protection from severe viral disease. In humans, virus-specific CD8⁺ T cell populations can persist for decades after vaccination^1,2^. Classical studies of humans and experimental models have linked long-term memory to self-renewal, proliferative capacity, and multipotency, establishing less differentiated, stem-like states as particularly favorable for persistence^3–7^. More recent models suggest that progressive effector differentiation is accompanied by epigenetic silencing of programs associated with quiescence and self-renewal, thereby potentially restricting memory potential^8^. Nevertheless, long-lived memory can arise from extensively proliferated effector populations that subsequently reacquire naive-associated features^9,10^. These findings indicate that effector differentiation does not necessarily preclude memory formation, even if less differentiated states retain an advantage during memory establishment and maintenance.

Studies of long-lived human memory have further revealed that conventional differentiation phenotypes do not fully capture the properties associated with persistence. Following SARS-CoV-2 infection, virus-specific CD8^+^ T cells persisting one year after infection exhibited stem-like features, including TCF1 expression, while retaining a predominantly CD45RA⁺ effector-memory phenotype^11^. Likewise, 40-60 years after vaccinia vaccination, virus-specific CD8^+^ T cells remained uniformly TCF1^+^ yet encompassed substantial populations with effector memory (T_EM_; CCR7⁻CD45RA⁻) and CD45RA-expressing effector memory (T_EMRA_; CCR7⁻CD45RA⁺) phenotypes – both classified as disseminated memory (TDM) under the recently proposed T cell nomenclature^12^ – despite the conventional association of these phenotypes with more differentiated states and reduced persistence^13^. The coexistence of stem-associated features and differentiated phenotypes is consistent with recent efforts to describe T cell states through combinations of distinct properties rather than fixed subsets^12^. Together, these observations suggest that properties conventionally associated with stem-like memory, such as TCF1 expression and lymphoid homing potential, are not necessarily coupled in long-lived human memory.

Vaccination against yellow fever virus (YFV) provides a unique opportunity for studying the development of durable human CD8^+^ T cell memory, eliciting a precisely timed primary response followed by durable memory^14^. Although CD8⁺ T cell responses to YFV vaccination target numerous epitopes across the viral proteome^15^, much of our detailed understanding of this process derives from studies of the immunodominant human leukocyte antigen (HLA)-A*02:01-restricted NS4B epitope. Studies of this response have shown that long-lived memory arises from extensively proliferated cells retaining open chromatin at effector loci^9^, identified long-lived naive-like memory with self-renewal capacity^16^, and described progressive enrichment of metabolically quiescent, naive-like cells^17^. Longitudinal clonal analysis has also suggested clonally biased differentiation trajectories within this response^18^. Yet how differences in early differentiation shape the architecture of long-lived human CD8^+^ T cell memory remains unclear. In particular, it remains unknown how initially divergent responses differ in their contraction dynamics and relative contribution to the memory pool over time, and whether they ultimately converge on a common memory phenotype or maintain distinct differentiation states.

Here, we longitudinally tracked 44 YFV-specific CD8^+^ T cell populations across seven HLA class I restrictions, comparing multiple epitope specificities within the same individuals from the early response into memory. We identified epitope-associated differences in early differentiation that were linked to subsequent phenotype and relative maintenance. Resting, less differentiated populations underwent less contraction and became relatively enriched over time, whereas activated, more differentiated populations exhibited more pronounced expansion–contraction dynamics but nevertheless established memory. Within a shared HLA background, early activation was associated with predicted peptide–HLA binding strength but not with naive precursor frequency. Phenotypic differences diminished during longitudinal follow-up but did not fully resolve. In a separate cohort of individuals vaccinated more than a decade earlier, epitope specificities associated with both early differentiation states were represented by phenotypically distinct populations with overlapping TCF1 expression. Together, these findings demonstrate that durable human CD8^+^ T cell memory can arise from divergent early differentiation states and suggest that epitope-associated phenotypic differences can persist for more than a decade after vaccination rather than fully converging on a common memory phenotype.

## Results

### Epitope-specific CD8^⁺^ T cell responses diverge early after yellow fever vaccination

To determine whether epitope-specific CD8⁺ T cell responses elicited by the same immune challenge occupy common or distinct early differentiation states, we longitudinally tracked YFV-specific CD8⁺ T cells using 44 peptide–major histocompatibility complex class I (pMHC-I) tetramers across seven HLA class I restrictions (Fig. 1a and Extended Data Fig. 1a, b). This experimental design enabled parallel comparisons of multiple epitope-specific populations within the same individuals, thereby controlling for host, vaccine, dose, and timing while varying the target epitope. The frequencies of these responses varied by approximately two orders of magnitude (Fig. 1a and Extended Data Fig. 1c).

**Figure 1.**
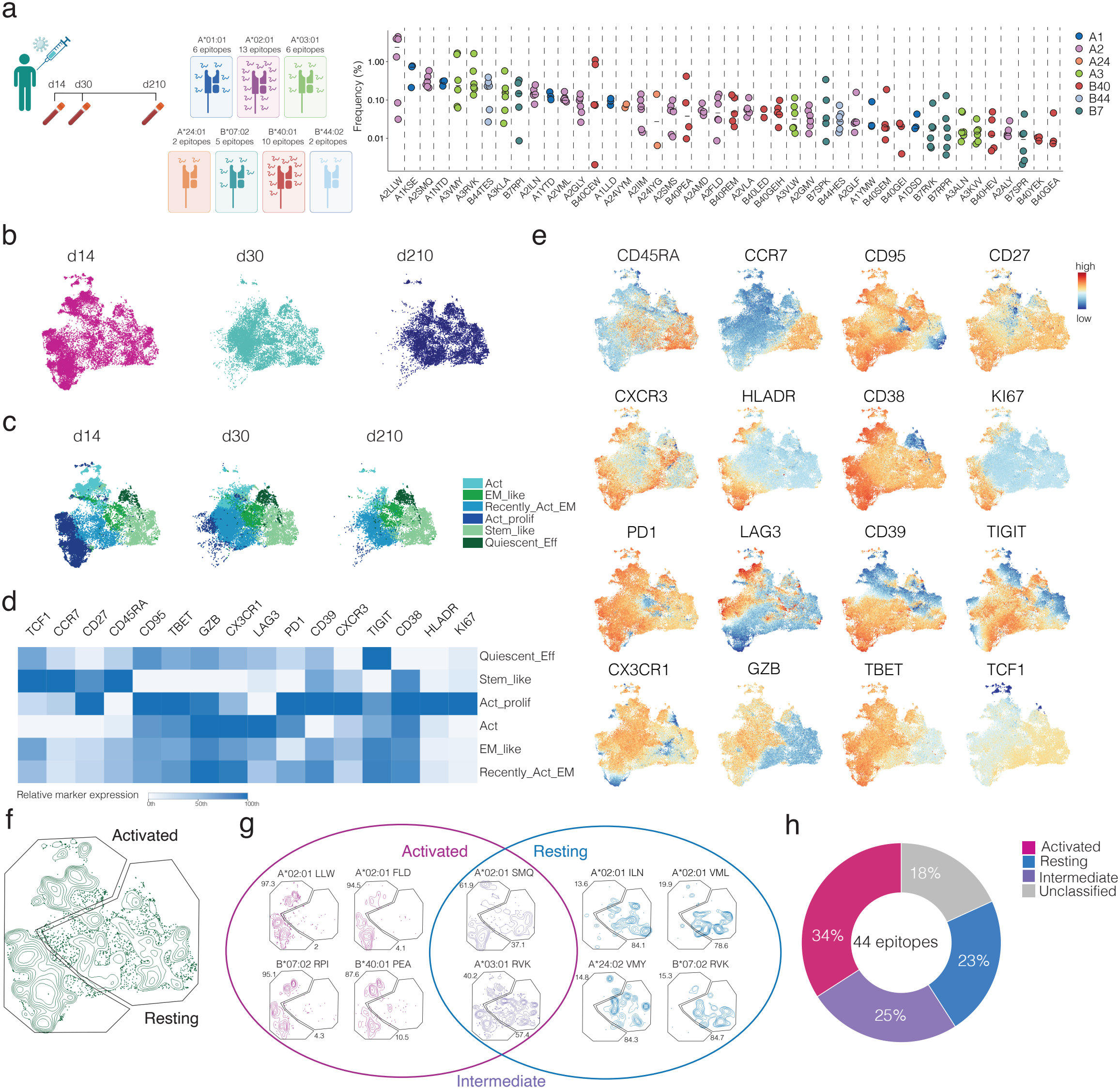
| Epitope-specific CD8^⁺^ T cell responses diverge early after yellow fever vaccination. **a**, Schematic of the longitudinal yellow fever vaccination cohort, sampling at days 14 (d14), 30 (d30) and 210 (d210), and summary of the 44 pMHC-I tetramers spanning seven HLA class I restrictions (left), frequencies at d14 of individual epitope-specific CD8^+^ T cell populations, colored by HLA restriction (right). Each point represents an epitope-specific population from a single donor (n = 30 donors). **b,** UMAP representation of YFV-specific CD8^+^ T cells at the three sampling time points. **c,** Distribution of six FlowSOM-derived metaclusters across the phenotypic landscape at each time point. **d,** Heatmap of marker expression across the six metaclusters. Colors indicate relative marker expression, scaled independently for each marker (0th–100th percentile). **e,** Expression of differentiation, activation, inhibitory and cytotoxic markers projected onto the phenotypic landscape. Colors indicate relative expression within each marker; intensity ranges were scaled independently. **f,** Definition of activated and resting regions within the phenotypic landscape at d14. **g,** Representative epitope-specific populations illustrating activated, resting and intermediate phenotypes. Numbers indicate the percentage of cells within the respective phenotypic regions. **h,** Distribution of the 44 epitope-specific populations classified according to their d14 phenotype: activated (15), resting (10), intermediate (11) or unclassified (8). Activated and resting classifications required >70% of cells in the corresponding region.

YFV-specific CD8^+^ T cells underwent substantial phenotypic remodeling over time (Fig. 1b). Unsupervised analysis resolved 25 primary FlowSOM clusters (Extended Data Fig. 1d), which were consolidated into six metaclusters based on hierarchical similarity (Extended Data Fig. 1e). Activated and activated/proliferating states predominated at day 14 (d14), intermediate states at day 30 (d30), and a mixture of cytotoxic and stem-like states at day 210 (d210) (Fig. 1c-e). However, activation was not uniform at d14. Although many YFV-specific CD8⁺ T cells exhibited the canonical HLA-DR^+^CD38^+^Ki-67^+^ activation phenotype, a substantial proportion occupied a phenotypically resting state early after vaccination (Fig. 1f).

The relative proportions of activated and resting cells differed across epitope-specific responses (Fig. 1g). Notably, contrasting differentiation states were observed even among responses restricted by the same HLA class I allotype: HLA-A*02:01-restricted LLWNGPMAV (LLW)- and FLDPASIAA (FLD)-specific populations were predominantly activated, whereas ILNDSGETV (ILN)- and VMLFILAGL (VML)-specific populations were predominantly resting. Other responses, including those targeting the SMQKTIPLV (SMQ) epitope, comprised substantial proportions of cells in both states. We therefore classified responses as activated or resting when more than 70% of the cells occupied the corresponding phenotypic state. Responses that met neither criterion were classified as intermediate, whereas low-frequency responses that could not be confidently assigned to any of these categories remained unclassified. Of the 44 epitopes examined, 15 elicited responses classified as activated (34%), 10 as resting (23%), 11 as intermediate (25%) and 8 remained unclassified (18%) (Fig. 1h).

Thus, YFV-specific CD8⁺ T cell responses elicited by the same vaccination displayed distinct early differentiation states, even among responses restricted by the same HLA class I allotype.

### Distinct early differentiation states precede divergent memory trajectories

Having identified divergent early differentiation states, we asked whether these were associated with distinct memory trajectories. For subsequent analyses, epitope-specific populations classified at d14 as activated or resting were termed initially activated (iACT) and initially resting (iREST), respectively. Because these groups were defined by their d14 phenotype, their initial separation was expected. We therefore examined whether these differences persisted as the responses transitioned into memory. Metacluster composition remained markedly different between iACT and iREST populations at d30 but became more similar by d210 (Fig. 2a). High-dimensional phenotypic analysis likewise revealed partial convergence over time, although the groups remained distinguishable at d210 (Fig. 2b). The residual separation mapped primarily onto a stemness–differentiation axis, with iACT populations maintaining higher T-bet expression, whereas iREST populations expressed higher levels of TCF1 (Fig. 2c). The iACT populations also expressed higher levels of cytotoxic markers throughout all time points, whereas intermediate populations generally occupied an intermediate phenotypic position (Fig. 2d and Extended Data Fig. 2a). Analysis of conventional memory-subset composition reinforced this distinction, with iACT populations transitioning from a predominantly T_EM_ phenotype at early time points toward increasing enrichment of T_EMRA_ cells. In contrast, iREST populations remained enriched for central memory (T_CM_) and T stem cell memory (T_SCM_) phenotypes throughout the observation period (Fig. 2e and Extended Data Fig. 2b), both broadly corresponding to secondary lymphoid organ-homing memory (TSM) cells under the recently proposed T cell nomenclature^12^.

**Figure 2.**
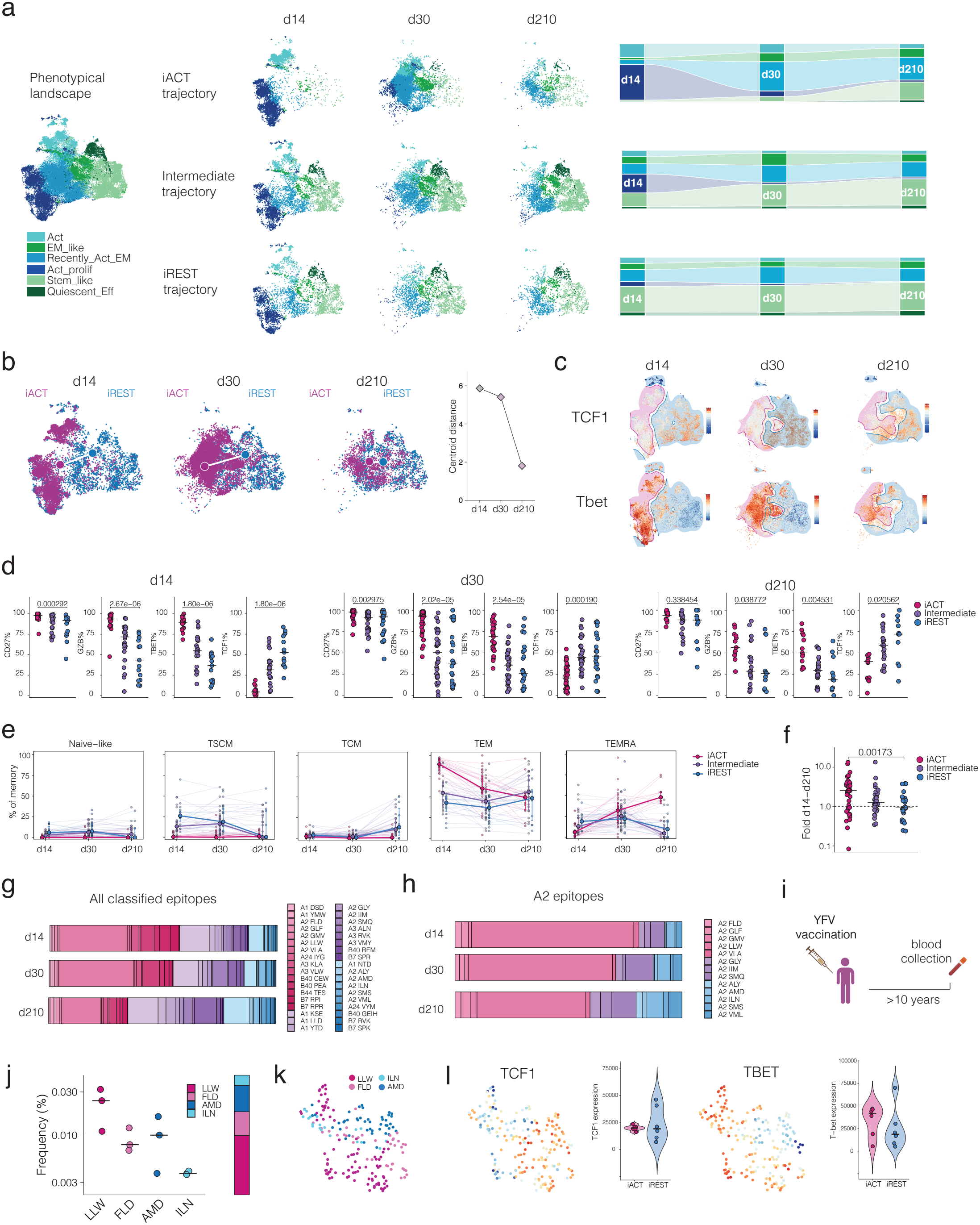
| Distinct early differentiation states precede divergent memory trajectories. **a,** UMAP visualization of initially activated (iACT), intermediate and initially resting (iREST) epitope-specific CD8^+^ T cell populations at d14, d30 and d210 (left); alluvial plots showing the relative distribution of the six phenotypic metaclusters over time (right). The ribbons summarize changes in population composition and do not track individual cell fates. **b,** Distribution of iACT and iREST populations within the phenotypic landscape at each time point; filled circles indicate the corresponding population centroids (left). Distance between iACT and iREST centroids in phenotypic space (right). **c,** TCF1 and T-bet expression projected onto the phenotypic landscape at each time point, with iACT and iREST regions indicated (>60% combined local density, after normalizing the two populations to equal weight). **d,** Frequencies of CD27^+^, granzyme B (GZB)^+^, T-bet^+^ and TCF1^+^ cells in iACT, intermediate and iREST populations at d14, d30 and d210. Each point represents an epitope-specific population from a single individual; horizontal bars indicate medians (populations with <20 parent events were excluded). P values were calculated using two-sided Wilcoxon rank-sum tests and adjusted using the Benjamini–Hochberg procedure. **e,** Longitudinal distribution of naive-like, stem cell memory (T_SCM_), central memory (T_CM_), effector memory (T_EM_) and CD45RA-expressing effector memory (T_EMRA_) subsets within iACT, intermediate and iREST populations. Individual trajectories (transparent lines) and group-level trends (solid lines) are shown. **f,** Fold contraction of epitope-specific populations, calculated as the d14/d210 frequency ratio; values >1 indicate contraction and values <1 indicate an increase in frequency. Dashed line indicates no net contraction (ratio = 1). iACT and iREST populations were compared using a two-sided Wilcoxon rank-sum test. **g,** Relative contribution of individual epitope-specific populations to the YFV-specific response at d14, d30 and d210. **h,** Relative contribution of individual HLA-A*02:01-restricted populations to the YFV-specific response at d14, d30 and d210. **g**–**h,** Contributions were calculated by summing antigen-specific frequencies across donors for each epitope and normalizing to the sum of frequencies across all included epitopes at each time point. **i,** Schematic of a separate cross-sectional cohort of three individuals sampled more than 10 years after YFV vaccination. **j**, Frequencies of selected antigen-specific populations (left) and relative contributions of these four specificities to the analyzed response (right). The iACT/iREST assignments were transferred by epitope identity from the longitudinal cohort. **k,** Phenotypic distribution of long-term LLW-, FLD-, AMD- and ILN-specific memory CD8^+^ T cells >10 years after vaccination. **l,** TCF1 and T-bet expression projected onto the long-term phenotypic landscape, with violin plots comparing iACT-associated and iREST-associated populations.

We next asked whether these distinct differentiation trajectories were associated with differences in long-term persistence. Most epitope-specific populations exhibited the expected expansion–contraction pattern (Extended Data Fig. 3), but iREST populations showed greater relative maintenance between d14 and d210 than iACT populations (Fig. 2f). This advantage in relative maintenance did not translate into a detectable difference in antigen-specific CD8⁺ T cell frequencies between the groups at d210, which remained strongly correlated with their respective frequencies at d14 (Extended Data Fig. 4a, 4b). Greater relative maintenance to d210 was associated with higher proportions of T_SCM_ and T_EMRA_ cells at d14, lower proportions of T_EM_ cells, and higher TCF1 expression (Extended Data Fig. 4c,d). Consistent with their reduced contraction, iREST populations accounted for an increasing fraction of the YFV-specific memory pool of CD8^+^ T cells over time (Fig. 2g, h).

The progressive enrichment of iREST populations raised the question of whether initially more differentiated responses nevertheless contribute to very long-lived memory. We therefore examined four HLA-A*02:01-restricted responses, comprising two iACT-associated specificities (LLW and FLD) and two iREST-associated specificities (AMDTISVFL, hereafter AMD, and ILN), in a separate cross-sectional cohort of three individuals vaccinated more than a decade earlier. Because these individuals were not sampled during the primary response, populations were assigned to the iACT or iREST group according to epitope identity, on the basis of the classification established in the longitudinal cohort (Fig. 2i). Responses of both types remained readily detectable at this late time point (Fig. 2j). Analysis of conventional memory-subset composition revealed that long-term responses in both groups comprised substantial early-differentiated compartments, alongside more differentiated effector memory populations (Extended Data Fig. 4e). Consistent with the incomplete phenotypic convergence observed during the first months after vaccination, populations corresponding to iACT and iREST-associated specificities remained largely segregated in phenotypic space more than a decade after vaccination (Fig. 2k and Extended Data Fig. 4f). This long-term phenotypic separation was partly reflected in the expression patterns of TCF1 and T-bet, with comparable TCF1 levels between the groups but a tendency toward higher T-bet expression in iACT populations (Fig. 2l).

Together, these data show that early differentiation states precede and predict the trajectory and relative persistence of human CD8^+^ T cell memory. Furthermore, the findings suggest that initially more differentiated responses establish long-lived memory that remains phenotypically divergent from its less differentiated counterpart more than a decade after vaccination.

### Single-cell analysis links early differentiation states to distinct signaling and metabolic programs

To corroborate our findings and characterize the molecular programs underlying the divergent early phenotypes, we analyzed a second cohort of yellow fever vaccinees by plate-based single-cell RNA sequencing (scRNA-seq). We sorted two iACT populations specific for the HLA-A*02:01-restricted epitopes LLW and FLD, and two iREST populations specific for ILN and VML, on days 14, 30, and 270 after vaccination (Extended Data Fig. 5a). Following exclusion of a small cluster of contaminating monocytes (Extended Data Fig. 5b), unsupervised clustering identified five major transcriptional states: activated, activated/proliferating, quiescent, cytotoxic, and stem-like (Fig. 3a). Despite relatively low levels of RNA detection, quiescent cells showed no consistent evidence of technical artifacts, as assessed by quality control metrics and stress- and dissociation-associated signatures (Extended Data Fig. 5c, d), supporting their classification as non-cytotoxic, transcriptionally quiescent cells (Extended Data Fig. 5e). In this independent dataset, the distribution of transcriptional states varied with time after vaccination (Fig. 3b), broadly recapitulating the flow cytometry findings. Activated and activated/proliferating states were more prominent at d14, whereas cytotoxic, quiescent, and stem-like states became increasingly represented during the memory phase (Fig. 3c, d).

**Figure 3.**
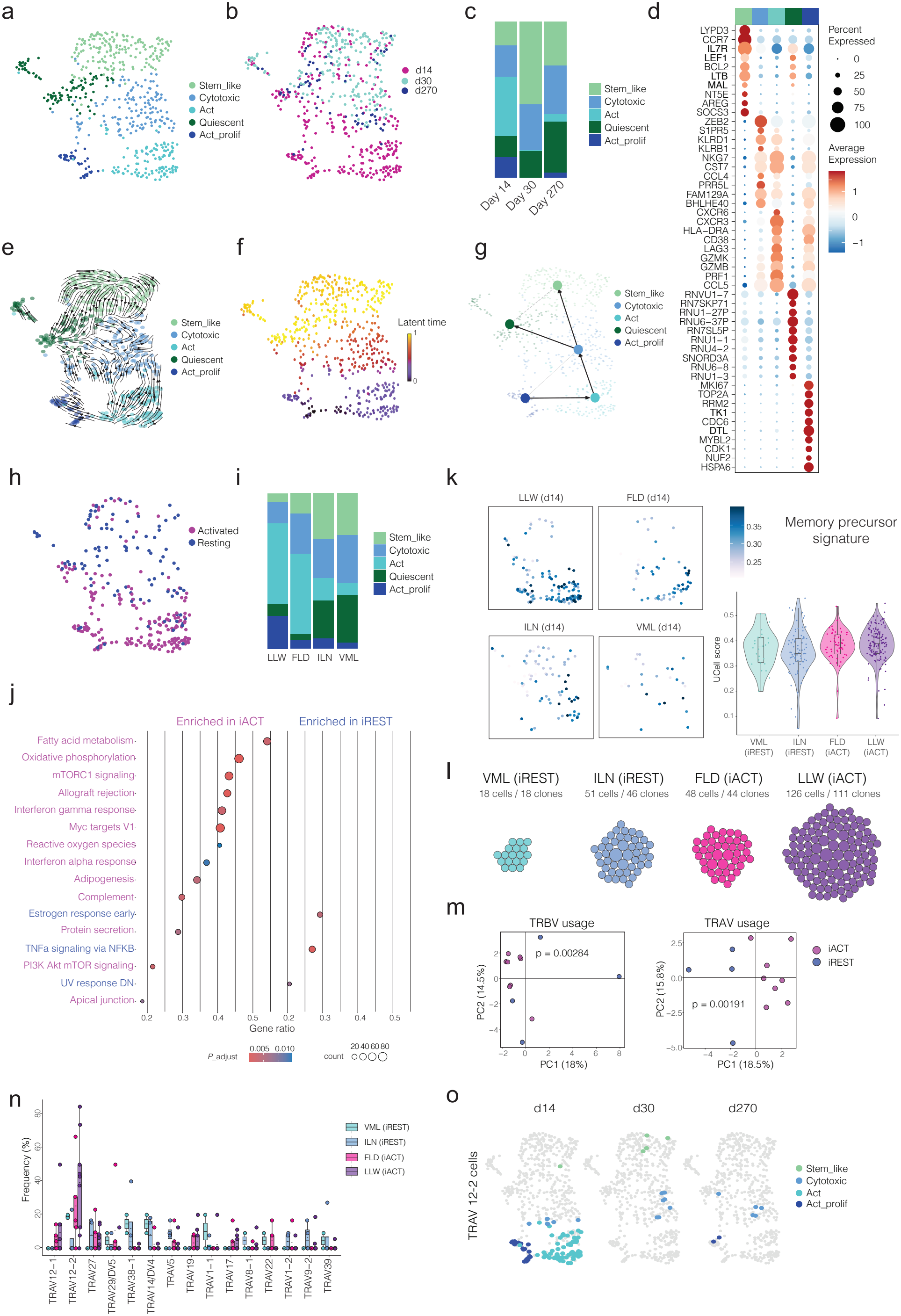
| Single-cell analysis links early differentiation states to distinct signaling and metabolic programs. **a,** UMAP visualization of five transcriptional states identified by single-cell RNA sequencing of tetramer-positive YFV-specific CD8^+^ T cells. **b,** Distribution of d14, d30 and d270 cells within the transcriptional landscape. **c,** Relative abundance of the five transcriptional states across time points. **d,** Dot plot of representative marker genes defining each transcriptional state. Dot size indicates the percentage of cells expressing each gene, and color indicates scaled average expression. **e,** RNA velocity streamlines projected onto the transcriptional landscape. **f,** RNA velocity-derived latent time. **g,** Partition-based graph abstraction (PAGA) representation of velocity-inferred connectivity between transcriptional states. **h,** Distribution of cells belonging to iACT and iREST epitope-specific populations within the transcriptional landscape at d14. **i,** Transcriptional-state composition of LLW-, FLD-, ILN- and VML-specific populations at d14. **j,** Gene-set enrichment analysis comparing iACT and iREST populations at d14, showing Hallmark pathways enriched in iACT (left) or iREST (right). The horizontal axis shows gene ratio, dot size indicates gene count and color indicates the adjusted P value. **k,** UCell scores for the memory-precursor transcriptional signature (Adamo et al., 2022), projected onto the transcriptional landscape of the four epitope-specific populations at d14 (left) and score distributions (right). **l,** TCR clonotype composition of LLW-, FLD-, ILN- and VML-specific populations at d14. Each circle represents a recovered TRB clonotype, with area proportional to the number of cells; colors distinguish epitope specificities. Cell and clonotype counts are indicated. **m,** Principal component analysis of TCR β-chain (TRBV) and α-chain (TRAV) variable-gene usage in iACT and iREST populations. Statistical significance was assessed using multivariate analysis of variance (MANOVA). **n,** Frequencies of selected TRAV genes across the four epitope-specific populations, colored by epitope specificity. **o,** Distribution of TRAV12-2-expressing cells within the transcriptional landscape at d14, d30 and d270, colored by transcriptional state.

Having defined these transcriptional states, we used RNA velocity to infer potential transitions between them during memory development. Velocity streamlines and latent time ordered cells from activated and activated/proliferating toward cytotoxic and memory-associated states (Fig. 3e, f). PAGA-based velocity connectivity further supported this overall trajectory at the cluster level, suggesting progression from proliferating through activated and cytotoxic states, followed by divergence toward stem-like and quiescent states (Fig. 3g). Complementary CellRank analysis resolved six macrostates, including two within the stem-like compartment, and revealed distinct patterns of inferred transitions (Extended Data Fig. 5f). The quiescent state exhibited the highest self-transition probability, consistent with relative transcriptional stability, whereas activated/proliferating cells preferentially transitioned toward activated states, and activated cells toward cytotoxic states. In contrast, stem-like states exhibited broader patterns of inferred transitions, including toward cytotoxic and quiescent states, compatible with the differentiation plasticity and multipotency associated with stem-like cells.

We next examined how iACT and iREST populations were distributed along the inferred differentiation trajectory. At d14, the four epitope-specific populations recapitulated their previously flow-defined phenotypic profiles, with LLW- and FLD-specific CD8^+^ T cells preferentially occupying activated and activated/proliferating states, whereas ILN- and VML-specific CD8^+^ T cells showed greater representation of quiescent and stem-like states (Fig. 3h, i). These differences were less pronounced at d30, in agreement with the flow cytometry findings and in line with progressive convergence of iACT and iREST populations (Extended Data Fig. 5g, h). A similar overall differentiation trajectory was also apparent when iACT and iREST populations were analyzed separately (Extended Data Fig. 5i, j).

We next asked which molecular programs accompanied these early differentiation differences. Gene set enrichment analysis of d14 populations revealed stronger activation-associated programs in iACT populations, including enrichment of the Hallmark allograft rejection signature as well as differences in metabolic and signaling pathways (Fig. 3j). In particular, iACT populations exhibited enrichment for gene signatures associated with mechanistic target of rapamycin complex 1 (mTORC1) signaling, consistent with stronger T cell receptor (TCR)-associated signaling, alongside programs associated with oxidative phosphorylation, fatty acid metabolism, MYC targets, and interferon responses. In contrast, iREST populations preferentially showed enrichment of tumor necrosis factor (TNF)/nuclear factor κB (NF-κB) signaling. Despite these pronounced differences in early differentiation and associated molecular programs, both iACT and iREST populations contained cells with a transcriptional memory-precursor signature (Fig. 3k), indicating that this program was not restricted to the less differentiated iREST responses.

Together, these findings corroborate the early divergence of iACT and iREST responses in an independent cohort, identify distinct signaling- and metabolism-associated transcriptional programs underlying these differences, and reveal the presence of memory-precursor signatures in both groups.

### Epitope-associated TCR features accompany divergent differentiation states

To determine whether the divergent differentiation states of iACT and iREST populations were accompanied by differences in clonal architecture, we examined the TCR repertoires of four epitope-specific responses. All four responses, encompassing both iACT and iREST populations, were broadly polyclonal (Fig. 3l and Extended Data Fig. 6a). Lower recovery at d30 and d270 limited the assessment of clonal diversity at these later time points (Extended Data Fig. 6a). Across the dataset, 373 of 393 unique TRB sequences (94.9%) were private, whereas 20 (5.1%) were shared between two or more individuals (Extended Data Fig. 6b, full list in Supplementary Table 1). Neither clonality nor repertoire richness differed significantly between the selected iACT- and iREST-associated responses (Extended Data Fig. 6c).

Although these diversity measures did not distinguish the two groups, their TCR variable-gene usage differed. Principal component analysis of TCR β-chain variable (TRBV) and α-chain variable (TRAV) gene usage revealed differences between iACT and iREST responses (Fig. 3m). In particular, TRBV9 and TRBV29-1 were preferentially represented among iACT and iREST responses, respectively (Extended Data Fig. 6d). The previously reported bias toward TRAV12-2 usage among LLW-specific CD8^+^ T cells^19^ was also apparent in our dataset. Notably, preferential TRAV12-2 usage was observed in the second iACT response, targeting the FLD epitope (Fig. 3n). Mapping TRAV12-2-expressing cells onto the transcriptional landscape revealed their preferential localization within activated and activated/proliferating states at d14, whereas the smaller numbers recovered at d30 and d270 predominantly occupied cytotoxic states (Fig. 3o). Finally, we examined whether TRAV12-2 usage was associated with CellRank-inferred differentiation outcomes. At the clonotype level, TRAV12-2 usage was associated with higher inferred fate probabilities for activated and activated/proliferating states and lower probabilities for quiescent and stem-like states, whereas no clear association was observed for the cytotoxic state (Extended Data Fig. 6e).

Together, these findings demonstrate that epitope-associated differences in TCR repertoire composition are associated with distinct transcriptional states and inferred differentiation outcomes, linking TCR variable gene usage to early CD8^+^ T cell differentiation programs.

### Predicted peptide–HLA binding affinity is linked to early differentiation states

Finally, we sought to identify factors associated with the emergence of iACT and iREST responses. Distinct early differentiation states were represented across multiple HLA restrictions and viral proteins, with no clear segregation according to either feature (Fig. 4a, b and Extended Data Fig. 7a, b). We therefore asked whether differences in naive precursor frequency were associated with early activation. Using tetramer staining and enrichment, we quantified naive precursor frequencies for HLA-A*02:01-restricted epitopes in ten YFV-unexposed donors (five per epitope). These epitopes constituted the largest HLA-matched epitope set encompassing both iACT and iREST responses. Naive precursor frequencies varied substantially across epitopes, with LLW-specific CD8^+^ T cells showing the highest frequency (Fig. 4c). However, mean precursor frequency did not correlate significantly with the proportion of activated cells at d14 (Fig. 4d) or with antigen-specific CD8^+^ T cell frequency at d210 (Extended Data Fig. 7c).

**Figure 4.**
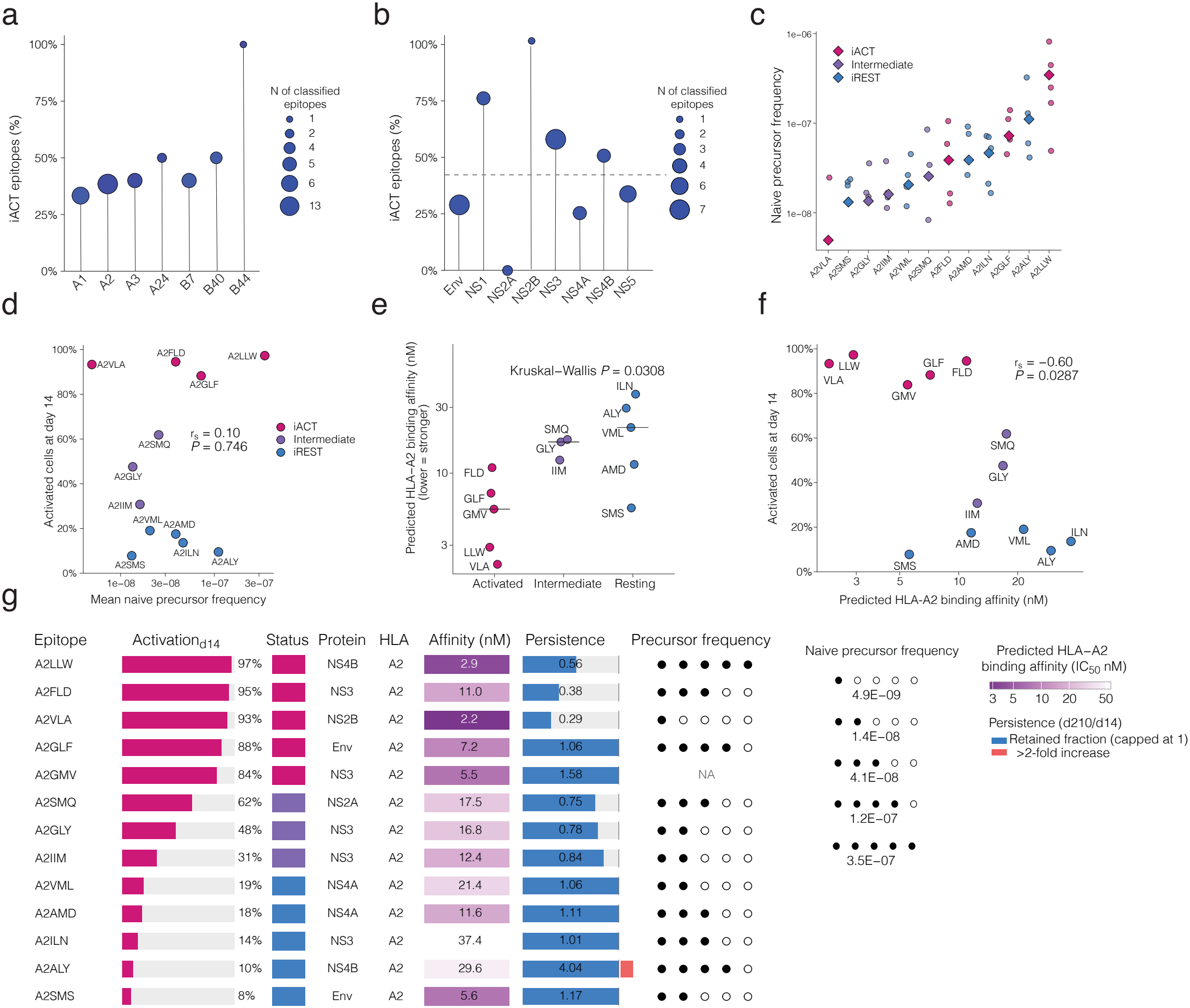
| Predicted peptide–HLA binding affinity is associated with early differentiation state a, **a,** Proportion of classified epitopes assigned to iACT within each HLA class I restriction. Symbol size indicates the number of epitopes analyzed. **b,** Proportion of classified epitopes assigned to iACT within each YFV protein-of-origin category. Symbol size indicates the number of epitopes analyzed. **c,** Naive precursor frequencies of HLA-A*02:01-restricted YFV-specific CD8^+^ T cell populations measured by tetramer enrichment in ten YFV-unexposed donors (five per epitope). Small points represent individual donors and diamonds indicate mean frequencies for each epitope. Colors indicate initial differentiation state. **d,** Correlation between mean naive precursor frequency and the proportion of activated cells at d14 across HLA-A*02:01-restricted epitopes. Spearman’s rank correlation coefficient (r_s_) and P value are indicated. Each point represents an individual epitope. **e,** Predicted peptide–HLA binding affinities for HLA-A*02:01-restricted epitopes grouped according to their d14 iACT, intermediate and iREST state. Each point represents an individual epitope, and horizontal bars indicate medians. Statistical significance was assessed using a Kruskal–Wallis test. **f,** Correlation between predicted peptide–HLA binding affinity and the proportion of activated cells at d14 across HLA-A*02:01-restricted epitopes. Each point represents an individual epitope, colored according to its differentiation-state classification. Spearman’s rank correlation coefficient (r_s_) and P value are indicated. **g,** Integrated analysis of HLA-A*02:01-restricted epitope-specific responses showing the proportion of activated cells at d14, initial differentiation-state classification, viral protein of origin, predicted peptide–HLA binding affinity (IC₅₀, nM), persistence, and naive precursor frequency. Lower predicted affinity values (nM) indicate stronger binding. Persistence values >1 indicate increased frequency; values <1 indicate decreased frequency. The precursor-frequency symbols summarize frequencies for each epitope rather than donor counts. Persistence was calculated for each epitope as the back-transformed median log₂(d210/d14) frequency ratio across donors with matched measurements. Blue bars represent the retained fraction, capped at 1 for visualization, while red markers indicate ratios greater than 2, corresponding to a more than twofold increase in frequency between d14 and d210.

We next hypothesized that differences in peptide–HLA binding affinity might contribute to the divergent early activation states, potentially by influencing the strength or duration of TCR stimulation. In light of the enrichment of mTORC1-associated transcriptional programs in iACT populations, we examined whether peptide–HLA binding affinity was associated with early differentiation. Across HLA restrictions, iREST-associated epitopes tended to exhibit weaker predicted peptide–HLA binding than epitopes associated with iACT and intermediate responses (Extended Data Fig. 7d). Furthermore, stronger predicted binding correlated with a greater proportion of activated cells at d14 (Extended Data Fig. 7e, left). This association weakened substantially following exclusion of HLA-A*02:01-restricted epitopes which constituted the largest group in the panel (Extended Data Fig. 7e, right). Among HLA-A*02:01-restricted responses, predicted peptide–HLA binding affinity differed significantly across the early differentiation states, with iACT-associated epitopes exhibiting the strongest predicted binding, iREST-associated epitopes the weakest, and epitopes associated with intermediate responses exhibiting intermediate binding affinities (Fig. 4e). Consistent with this graded relationship, stronger predicted peptide–HLA binding correlated with a greater proportion of activated cells at d14 (Fig. 4f). However, this relationship was not absolute, as epitopes with comparable predicted affinities elicited responses with distinct early differentiation states (Fig. 4g). Integrative analysis of early activation, relative persistence, naive precursor frequency, and predicted peptide–HLA binding across the HLA-A*02:01-restricted responses revealed that predicted binding strength was most closely associated with the early differentiation state, whereas precursor frequency and persistence varied more independently across epitopes (Fig. 4g; broader epitope panel in Extended Data Fig. 7f).

Together, these findings identify predicted peptide–HLA binding affinity as a correlate of early activation and differentiation among HLA-A*02:01-restricted CD8⁺ T cell responses, whereas no significant association was detected with naive precursor frequency.

## Discussion

Less differentiated CD8⁺ T cells possess substantial self-renewal and proliferative capacity, linking restrained differentiation to memory potential^4–7^. Whether this relationship necessitates convergence on a common differentiation trajectory for the establishment of durable human memory, however, remains unresolved. By longitudinally tracking 44 epitope-specific populations across seven HLA class I restrictions, we identified divergent early differentiation states within a single vaccination setting. Less differentiated iREST populations exhibited greater relative maintenance during the first months after vaccination, whereas specificities associated with both iACT and iREST states were represented by phenotypically distinct populations in individuals vaccinated more than a decade earlier. Thus, an early persistence advantage did not restrict long-term memory to less differentiated responses.

An important feature of our study is the comparison of multiple epitope-specific responses within the same individuals. Previous YFV studies have characterized differentiation within individual epitope specificities and revealed substantial variation in the dynamics and phenotypes of responding clonotypes^14,20^. Our analysis adds an epitope-resolved perspective: populations responding to the same vaccine in the same host differed systematically in their early activation and subsequent differentiation. The selected epitope-specific populations examined by single-cell sequencing exhibited diverse, predominantly private TCR repertoires, yet displayed distinct population-level differentiation biases. These patterns thus extended across multiple clonotypes within individual epitope-specific responses, supporting epitope specificity as a biologically meaningful unit for comparing differentiation trajectories. Whether this organization reflects shared antigen presentation conditions, differences in the recruited TCR repertoires, or a combination of both, remains unresolved. Nevertheless, our findings show that responses targeting different epitopes of the same virus follow distinct differentiation trajectories.

The presence of phenotypically resting populations at d14 raises an important question regarding their earlier activation history. Cells within iREST populations may undergo activation in draining lymph nodes and subsequently return rapidly to quiescence, or they may acquire memory-associated features while undergoing comparatively limited effector differentiation. Previous studies of human YFV vaccination have demonstrated that naive-like memory cells can retain evidence of extensive earlier proliferation and effector differentiation, whereas studies in experimental models have shown that effector cells can re-express naive-associated programs during memory development^9,10^. Our peripheral blood sampling strategy does not allow us to distinguish between these possibilities: the designation iREST refers to the phenotypic state observed at d14 and does not imply an absence of prior activation. Nevertheless, the presence of substantial antigen-specific populations outside the canonical HLA-DR⁺CD38⁺Ki-67⁺ phenotype has practical implications. Although such activation signatures have been used to quantify acute vaccine-induced responses^21^, restricting analysis to this compartment would underestimate the magnitude of the antigen-specific cells present at d14 and disproportionately underrepresent responses targeting iREST-associated epitopes.

The relative maintenance advantage of iREST populations is consistent with the preferential persistence of less differentiated cells, including the recently described enrichment of metabolically quiescent, naive-like memory within the immunodominant YFV NS4B response^17^. However, differentiation dynamics within individual epitope-specific responses and differences between such responses address distinct biological questions. A response may become progressively less differentiated over time while remaining phenotypically distinct from other responses to the same virus. In our longitudinal cohort, iACT and iREST populations underwent partial phenotypic convergence but remained distinguishable at d210. The advantage of iREST populations concerned relative maintenance rather than the ultimate magnitude of the memory response: iREST populations underwent less contraction, whereas antigen-specific CD8^+^ T cell frequencies at d210 remained strongly associated with early response magnitude and did not differ significantly between the two groups. In the separate long-term cohort, responses corresponding to both classes of epitope specificity remained detectable and phenotypically distinguishable, with overlapping levels of TCF1 expression. Thus, the acquisition or reacquisition of memory-associated features need not result in convergence on a uniform memory phenotype. This interpretation is also consistent with the observation of SARS-CoV-2-specific CD8^+^ T cells combining TCF1 expression with an effector-memory phenotype one year after infection^11^.

Several observations point to potential mechanisms underlying these early differences. Naive precursor frequency showed no detectable association with early activation among the HLA-A*02:01-restricted responses examined. Within this shared HLA background, stronger predicted peptide–HLA binding was associated with a greater proportion of activated cells at d14. Together with the enrichment of mTORC1-associated transcriptional programs in iACT populations, these findings support a model in which differences in antigen presentation may contribute to the intensity or duration of early TCR stimulation. TCR variable-gene usage also differed between the two groups: the previously described bias toward TRAV12-2 usage among LLW-specific cells was prominent in FLD-specific cells and was associated with activated transcriptional states. However, Bovay et al.^19^ found this bias already in the naive LLW-specific repertoire and reported no per-cell functional advantage, cautioning against equating preferential variable gene usage with enhanced TCR signaling. Similarly, the corresponding CellRank associations inferred transitions between transcriptional states rather than direct measures of cellular survival. Importantly, memory-precursor signatures were present in both response classes, consistent with the retention of memory potential within activated effector populations and with mechanisms that generate progeny with divergent differentiation states during early stimulation^4,22,23^.

How these populations are sustained over time represents a distinct biological question. The persistence of individual long-lived cells, self-renewal within differentiated compartments, and replenishment from less differentiated precursors could all contribute to their maintenance. The slow but ongoing turnover of human YFV-specific memory illustrates that long-term population persistence can coexist with cellular renewal^9^. Anatomical compartmentalization adds further to this complexity: cells belonging to the same clonotype can display distinct differentiation programs across anatomical compartments^24,25^. Circulating phenotypes may therefore represent only part of a broader clonal population maintained across tissues. Together with the presence of memory-precursor programs across populations with divergent early differentiation states, these observations motivate separating the mechanisms that sustain memory from the phenotype of its circulating members. Determining which properties conventionally associated with stemness are required for durable memory, and which merely coexist with it, will require tissue-resolved analyses of cellular renewal and lineage relationships.

Several limitations define the scope of our conclusions. Longitudinal sampling extended to d210, or d270 in the single-cell cohort, whereas the analysis on memory more than a decade after vaccination was performed in a separate cross-sectional cohort, with response classes assigned according to epitope identity. The latter analysis therefore establishes the long-term representation of these specificities rather than demonstrating uninterrupted persistence of individual cells or maintenance of their phenotypes. Moreover, peripheral blood sampling does not capture differentiation or redistribution across tissues. The single-cell analyses were restricted to four HLA-A*02:01-restricted epitope specificities, with uneven recovery across populations and time points. Furthermore, predicted peptide–HLA binding affinity and transcriptional pathway enrichment do not provide direct measurement of antigen presentation or TCR signaling. Finally, our analyses addressed the abundance and differentiation states of antigen-specific populations rather than their comparative recall capacity or protection.

Overall, these findings demonstrate that early differentiation states are associated with differences in relative maintenance without defining a single differentiation trajectory for durable human CD8⁺ T cell memory. Epitope specificities associated with divergent early differentiation states are represented by phenotypically distinct populations more than a decade after vaccination. These observations shift the focus from convergence on a common memory phenotype toward understanding how distinct differentiation programs can support the establishment and long-term maintenance of immunological memory.

## Methods

### Human participants, study design and ethics

In this study, healthy individuals were recruited and vaccinated with the live-attenuated YFV-17D vaccine (Stamaril, Sanofi). The primary cohort was recruited beginning November 2017 at Karolinska Institutet, Stockholm, Sweden^26,27^. The study was approved by the Stockholm Regional Ethical Review Board (2017/1433-31/1) and the Swedish Medical Products Agency (5.1-2017-52376) and registered under EudraCT 2017-002137-32. Eligible participants were healthy adults aged 18–55 years with no known history of infection with or vaccination against YFV, tick-borne encephalitis virus (TBEV) or Japanese encephalitis virus (JEV). Key exclusion criteria included immunodeficiency, autoimmune disease, immunosuppressive treatment and pregnancy. Written informed consent was obtained from all participants. Participants received the YFV vaccine concomitantly with either the TBEV or JEV vaccine, administered in the same or contralateral arm according to the study protocol. Peripheral blood was collected at days 7, 14, 30 and 210 after vaccination. For the present study, samples from 30 participants were analyzed by spectral flow cytometry at days 14, 30 and 210 after vaccination. A secondary cohort was recruited in a clinical study at the Department of Infectious Diseases, Karolinska University Hospital, Stockholm, Sweden, beginning in September 2023 (Stockholm Regional Ethical Review Board 2023/06442-01). Eligible participants were healthy adults aged 18–65 years with no reported history of yellow fever or previous YFV vaccination. Key exclusion criteria included immunodeficiency, autoimmune disease, immunosuppressive treatment and pregnancy. Individuals received the same live-attenuated YFV-17D vaccine and were sampled at days 14, 30 and 270 after vaccination. Samples from four participants were selected for plate-based single-cell RNA sequencing. For analysis of long-term memory, four HLA-A*02:01-restricted YFV-specific responses (LLW, FLD, AMD and ILN) were investigated in three HLA-A*02:01-positive individuals from a separate cross-sectional cohort of four participants sampled more than 10 years after vaccination. Sampling of individuals vaccinated more than 10 years earlier and of healthy YFV-unexposed donors for naive precursor analyses was approved by the Swedish Ethical Review Authority (2022-03195-02). Demographic characteristics, HLA characterization and co-vaccination regimens of the study participants are provided in Supplementary Table 2. For all cohorts, peripheral blood mononuclear cells (PBMCs) were isolated via standard density gradient centrifugation and cryopreserved in fetal bovine serum (FBS) containing 10% dimethyl sulfoxide (DMSO).

### Peptide–MHC class I tetramers

HLA class I monomers were generated as previously described^28^. Biotinylated peptide-MHC-I (pMHC-I) monomers were conjugated by adding fluorochrome-conjugated streptavidin at a 4:1 monomer-to-streptavidin molar ratio, to produce tetrameric pMHC-I complexes. A panel of 44 YFV-specific pMHC-I tetramers spanning seven HLA class I restrictions was used to identify and characterize antigen-specific CD8^+^ T cell populations (see Supplementary Table 3). Individual antigen-specific probes were selected according to donor HLA restriction.

### Tetramer staining and spectral flow cytometry

Cryopreserved PBMCs were thawed, resuspended in complete medium and seeded at 1-2 x 10^6^ cells/well. Cells were first incubated with a LIVE/DEAD fixable viability dye (Invitrogen, catalog number L34957) and dasatinib (STEMCELL Technologies, catalog number 73082) at 50 nM final concentration in phosphate-buffered saline (PBS) for 10 minutes at room temperature. After incubation, fluorochrome-conjugated HLA class I tetramers, anti-CCR7, anti-CX3CR1 and anti-CXCR3 antibodies were added to the cells and incubated for 10 minutes at 37°C, followed by staining for the remaining surface markers at room temperature. Cells were then fixed, permeabilized and stained for intracellular markers at room temperature. Acquisition was performed on an Aurora spectral flow cytometer (Cytek Biosciences). Analysis was performed using FlowJo for initial quality control and OMIQ (omiq.ai) for downstream analysis. Dimensionality reduction using uniform manifold approximation and projection (UMAP) and unsupervised clustering using FlowSOM were performed in OMIQ using default algorithm settings. Twenty-five FlowSOM clusters were subsequently consolidated into six metaclusters based on hierarchical clustering of phenotypic marker expression.

### Naive precursor enrichment

Naive precursors for selected HLA-A*02:01-restricted YFV epitopes were quantified by tetramer staining and magnetic enrichment as previously described^13^ using PBMC samples from ten YFV-unexposed donors (five per epitope). Briefly, 2 x 10^6^ cells were separated for tetramer staining of pre-enriched fractions (see tetramer staining). Approximately 1 x 10^8^ cells were incubated with Dasatinib (STEMCELL Technologies, catalog number 73082) at 50 nM final concentration for 10 minutes at room temperature, followed by incubation with PE-conjugated tetramers for 1 hour at room temperature. Cells were then washed and incubated with PE-conjugated Micro-beads (Miltenyi Biotec, catalog number 130-048-801) for 20 minutes at 4°C and then added to MS columns (Miltenyi Biotec, catalog number 130-122-727). After washing, columns were eluted, and PE-enriched fractions were seeded in a V-bottom plate and stained as described above. Naive antigen-specific CD8⁺ T cells were identified as viable, singlet, CD3⁺CD8⁺tetramer⁺CD45RA⁺CCR7⁺CD95⁻ cells. Precursor frequencies were calculated by dividing the number of naive tetramer⁺ cells recovered after enrichment by the estimated number of CD8⁺ T cells in the input sample, determined from the total PBMC input and the proportion of live CD8⁺ T cells among singlets measured before enrichment.

### Classification of early activation states

Activated and resting phenotypes were defined within the d14 phenotypic landscape using a UMAP representation based on all available markers. Epitope-specific populations in which >70% of cells occupied the activated or resting region at d14 were designated initially activated (iACT) or initially resting (iREST), respectively. Adequately sampled populations without a predominant activated or resting phenotype were classified as intermediate, while low-frequency populations (<20 events) that could not be assigned confidently were left unclassified. The d14 classification was retained for the corresponding epitope-specific populations at d30 and d210 to compare subsequent differentiation trajectories.

### Predicted peptide–HLA binding

Peptide–HLA class I binding affinities were predicted using NetMHCpan 4.1b^29^ (https://services.healthtech.dtu.dk/services/NetMHCpan-4.1/). Amino acid sequences of the investigated YFV epitopes were submitted together with their restricting HLA class I allotypes, and binding affinity (BA) predictions were obtained. For analyses restricted to HLA-A*02:01, we used predicted IC₅₀ values (nM). For analyses pooling HLA restrictions, we used allotype-specific binding-affinity percentile ranks (%Rank_BA). Lower values indicate stronger predicted binding for both measures. We compared predicted binding across the iACT, intermediate and iREST groups using the Kruskal–Wallis test and assessed its association with the proportion of activated cells at d14 using Spearman’s rank correlation. We repeated the pooled correlation after excluding HLA-A*02:01-restricted epitopes.

### Plate-based single-cell RNA sequencing

#### Sample processing and single-cell library preparation

CD8+ T cells binding tetramers loaded with selected HLA-A*02:01-restricted epitopes (LLW, FLD, ILN and VML) from four individual donors were index-sorted individually into 384-well plates (days 14, 30 and 270 after vaccination). Single-cell full-length transcriptomes were prepared by Xpress Genomics (Stockholm, Sweden) using the Smart-seq3xpress protocol^30^ with 8-bp well barcodes and 11-bp UMIs encoded in the i5 index read. Pooled libraries were sequenced on a DNBSEQ-G400 (MGI) in paired-end mode at Xpress Genomics (Stockholm, Sweden).

#### Read preprocessing, alignment and gene quantification

Raw FASTQ reads were processed with zUMIs v2.9.7^31^, including barcode and UMI extraction, read trimming, alignment, UMI collapsing and per-cell count matrix generation. Reads were aligned to the GRCh38 primary assembly with STAR v2.7.11b^32^ using the GENCODE v44 primary gene annotation^33^. zUMIs was configured with the Smart-seq3-compatible parameters (internal UMI parsing, strandedness = unstranded, intron inclusion = yes) and expected-barcode filtering against the plate-specific well-barcode list. zUMIs output files (BAM, UMI counts and intron/exon counts) were used as input to downstream analyses. The zUMIs UMI count matrix was imported into R and loaded as a Seurat v5.6.0 object^34^. Cells were only retained for downstream analyses if they expressed ≥ 500 unique genes and had < 15 % mitochondrial UMI counts. Cohort metadata (donor, time point, epitope, plate barcode) were attached from the index-sort plate map. From 683 wells with recovered gene-expression data, 587 cells passed QC. A single CD14^+^LYZ^+^FCN1^+^ cluster (14 cells) representing sort-carryover monocytes was then excluded, yielding a final object of 573 cells (cell counts per donor per epitope are provided in Supplementary Table 4). No batch correction was performed, as the samples were processed using the same Smart-seq3xpress protocol and sequencing run. Instead, donor effects were accounted for statistically, where applicable, by using donor as a random effect in linear mixed-effects models.

#### Normalization, dimensionality reduction and clustering

Counts were log-normalized with *NormalizeData* (LogNormalize, scale factor 10,000). The 2,000 most variable features were selected with *FindVariableFeatures* and TCR VDJ and constant-region genes (patterns ^TR[ABGD][VDJC]) were excluded from this list before downstream dimensionality reduction to prevent clonal expansions from driving clustering. Data were scaled with *ScaleData* on the filtered variable features, principal components were computed with *RunPCA* (50 components), and a shared nearest-neighbour graph was built on the first 30 PCs with *FindNeighbors*. Unsupervised clustering was performed with *FindClusters* (Louvain, resolution 0.6). The UMAP embedding was computed with *RunUMAP* (30 PCs, min_dist = 0.3, n_neighbors = 30)^35^.

#### Cluster annotation and differential expression

For each cluster, we identified marker genes using *FindAllMarkers* (Wilcoxon rank-sum test, min.pct = 0.20, logfc.threshold = 0.25, Bonferroni-adjusted P values). We compared the top markers with canonical T cell markers and annotated the five clusters as activated, activated/proliferating, quiescent, cytotoxic and stem-like. For quality-control analyses, three transcriptional signatures were scored using UCell: a dissociation-associated signature (*ATF3, BTG2, CEBPB, CEBPD, CXCL1, CXCL2, DUSP1, EGR1, FOS, FOSB, HSPA1A, HSPA1B, HSPB1, HSPE1, IER2, IER3, JUN, JUNB, JUND, NFKBIA, NFKBIZ, NR4A1, PPP1R15A, SOCS3, ZFP36, GADD45B*), a heat-shock protein and unfolded-protein-response signature (*HSPA1A, HSPA1B, HSPA6, HSPA8, HSPB1, HSP90AA1, HSP90AB1, DNAJB1, DNAJB6, DDIT3, ATF4, XBP1, HERPUD1, HSPA5*), and an immediate-early gene signature (*FOS, FOSB, JUN, JUNB, JUND, EGR1, EGR2, EGR3, ARC, NR4A1, NR4A2, NR4A3, DUSP1*). Signatures were scored independently using raw RNA counts with maxRank = 1500; genes not detected in the dataset were excluded before scoring.

Differentially expressed genes were calculated with *FindMarkers* between the groups of interest (Wilcoxon rank-sum, same thresholds), with TCR variable, diversity, joining and constant genes, Ig genes, MT-, RP[LS]-encoded ribosomal transcripts and a known lincRNA artifact (AC233755.1) removed from the ranked lists.

#### Gene set enrichment analysis

For GSEA, genes were ranked by signed log2 fold-change from the group-level Wilcoxon test and used as input to *clusterProfiler::GSEA* v4.20.2^36^ against the MSigDB Hallmark collection obtained with msigdbr v26.1.1^37^. Enrichment was two-sided (scoreType = “std”), minimum and maximum gene-set sizes were 10 and 500, p-value cutoff 0.25 for display, and p-values were adjusted by the Benjamini-Hochberg method. GO Biological Process enrichment used *clusterProfiler::gseGO* with the org.Hs.eg.db v3.23.1 annotation. Hallmark dot plots were generated with *clusterProfiler::dotplot*.

#### Signature scoring (UCell)

Per-cell signature scores were computed with UCell v2.16.0^38^, which calculates a rank-based score robust to differences in sequencing depth and does not require prior cell-level normalization. The memory-precursor signature (TRBV3-1, TRAV3, *TXNIP*, TRAV26-1, *KLRG1*, TRBV2, *HLA-DPA1*, *CCL4*, *HLA-DQA1*, *KLRF1*, *GZMM*, *BTG1*, *IFI44L*, *PIK3R1*, *IFI6*, *JUNB*, *CXCR4*, *NKG7*, *HLA-C*, *B2M*, *PTPRC*) was derived from Adamo et al.^11^. Scoring was performed on raw counts (slot = “counts”) with maxRank = 1500 and reported as the per-cell UCell score. Per-epitope distributions were plotted as violin plots (ggplot2 *geom_violin*, scale = “width”, trim = FALSE) with overlaid boxplots and jittered individual-cell points. Pairwise comparisons between epitope groups used two-sided Mann-Whitney U tests. Because four signature genes are TCR variable-region genes (TRBV3-1, TRAV3, TRAV26-1, TRBV2), we repeated the per-epitope scoring after removing them (17-gene version). The TR-gene contribution was a uniform downward shift of ≈ 0.07 UCell units across all four epitopes (variability across epitopes < 0.005 units), and the LLW vs ILN difference remained significant in both the full and minus-TR versions.

#### TCR reconstruction and repertoire analysis

Paired TRA and TRB chains were reconstructed per well with TRUST4 v1.1.6.1^39^ run on the zUMIs sorted BAM files and using the human IMGT reference (bcrtcr.fa and IMGT+C.fa). When multiple α or β chains were detected, the chain with the highest read support was selected for each locus. Non-productive chains (CDR3 containing a stop codon or frameshift) were excluded.

TCR was reconstructed for 448 cells (n = 300 paired TCR, n = 148 TCRb chain only). To calculate repertoire metrics (clonality, diversity), TRBV usage and shared CDR3 sequences, per-sample (Donor, day, epitope) repertoire tables were exported in a MiXCR-compatible format and analyzed with immunarch v0.10.3^40^. For each epitope at each time point, TRB repertoires were visualized as packed-circle (bubble) plots in which each circle represents one unique TRB clonotype, circle area is proportional to the number of cells carrying that CDR3, and colors distinguish epitope specificities. Circle positions were computed with the R package packcircles v0.3.6 using *circleProgressiveLayout* and plotted with ggplot2 *geom_polygon*.

#### RNA velocity

Spliced and unspliced counts for RNA-velocity analysis were quantified with velocyto v0.17.17^41^ run in the generic *run* mode on the pooled, cell-barcode-tagged zUMIs BAM, with the plate-specific whitelist supplied via *-b <WHITELIST>* so that spliced/unspliced counting is performed per cell (each unique CB tag = one cell). Because zUMIs stores cell barcodes in the “BC” BAM tag whereas velocyto expects “CB”, BAMs were retagged with a short samtools (v1.24) / Python helper that replaces BC with CB. The modified BAM files were then sorted to generate position-sorted and cell-sorted versions as required by velocyto. The GENCODE v44 primary annotation with spike-in entries removed was used as the velocyto gene transfer format (GTF). Spliced and unspliced loom files were loaded into scanpy v1.11.5^42^, merged with the UMAP, PCA, and cluster annotations from the Seurat object, and processed with scVelo v0.3.4^43^. Preprocessing used *scv.pp.filter_and_normalize* (min_shared_counts = 10, n_top_genes = 2000) and *scv.pp.moments* (n_pcs = 30, n_neighbors = 30). The full dynamical model was fitted with *scv.tl.recover_dynamics* followed by *scv.tl.velocity* (mode = “dynamical”) and *scv.tl.velocity_graph*. Latent time was computed with *scv.tl.latent_time*. Streamplot projections and PAGA overlays were drawn with *scv.pl.velocity_embedding_stream* and *scv.pl.paga*. Group-specific velocity models (iACT = LLW+FLD; iREST = ILN+VML) were fitted on the respective cell subsets with identical parameters.

#### Trajectory inference and fate probabilities (CellRank)

Trajectory inference was performed with CellRank v2.0.7^44,45^. A composite kernel combining a VelocityKernel (weight 0.8) and a ConnectivityKernel (weight 0.2) was estimated and used to initialize a Generalized Perron Cluster Analysis (GPCCA) estimator. The Schur decomposition was computed on the first N+2 components (N = number of requested macrostates) and macrostates were identified using *compute_macrostates(cluster_key = “seurat_clusters”)*. Six macrostates were resolved, corresponding to the five annotated transcriptional states, with the stem-like state represented by two macrostates. Terminal states were identified with *predict_terminal_states*. For each cell, absorption (fate) probabilities toward each terminal macrostate were then computed with *compute_fate_probabilities*, which solves the Markov-chain absorption equation on the combined kernel and returns, for every cell, a non-negative probability vector summing to 1 across terminal states. The probabilities associated with the two stem-like macrostates were summed to obtain p(stem-like), while p(quiescent) represented the probability of reaching the quiescent macrostate. Associations between TRAV12-2 usage and probability of reaching a defined macrostate were quantified at the clone level after averaging per-cell probability within each unique TCR clonotype with per-donor stratification. Cross-donor pooling used a linear mixed-effects model (statsmodels v0.14.6, *MixedLM*) with donor as a random effect and TRAV12-2 identity as the fixed effect. Both the full model (*y ∼ C(V_gene) + (1|donor)*) and the null model (*y ∼ 1 + (1|donor)*) were fit by maximum likelihood (*reml = False*) using the L-BFGS optimizer, as REML log-likelihoods are not comparable across models with different fixed-effect structures. Effect estimates and Wald 95% confidence intervals were calculated separately for each inferred fate. Models were not fitted when any level had fewer than three observations, and sensitivity to donor composition was assessed by leave-one-donor-out refits.

#### Software and packages

Alignment and TCR reconstruction used STAR v2.7.11b (within zUMIs v2.9.7), TRUST4 v1.1.6.1, samtools v1.24 and velocyto v0.17.17. Python-based downstream analyses ran in a dedicated environment with Python v3.11.15 (scanpy v1.11.5, scVelo v0.3.4, CellRank v2.0.7, anndata v0.12.19, numpy v1.26.4, scipy v1.17.1, pandas v2.3.3, statsmodels v0.14.6, python-igraph v1.0.0, stringdist (unversioned), matplotlib v3.11.1, seaborn v0.13.2, scikit-learn v1.9.0, openpyxl v3.1.5). R-based analyses used R v4.6.1 with Seurat v5.6.0, UCell v2.16.0, immunarch v0.10.3, clusterProfiler v4.20.2, msigdbr v26.1.1, org.Hs.eg.db v3.23.1, lme4 v1.1, lmerTest v3.1, emmeans v1.10, packcircles v0.3.6, ggraph v2.x, igraph v2.x, stringdist v0.9, data.table v1.18.6.1, ggplot2 v4.0.3, patchwork v1.3.2, openxlsx v4.2.9, dplyr v1.2.1, tidyr v1.3.2, stringr v1.6.0 and ggrepel v0.9.8.

### Statistical analysis

Unless otherwise specified in figure legends, comparisons of continuous variables between two groups used two-sided Mann-Whitney U tests. Comparisons across more than two groups used Kruskal-Wallis tests, except for cross-donor inferential comparisons which used donor-aware tests as described in the respective section. Variance in principal component analysis (PCA) was assessed with the Pillai-Bartlett test of multivariate analysis of variance (MANOVA) of all principal components. Gene-set-level p-values from GSEA (Hallmark and GO BP) were adjusted with the Benjamini-Hochberg procedure. For TCR analyses, (donor, day, epitope) strata containing fewer than five cells were excluded from statistical testing but retained in descriptive plots. Statistical tests, sample sizes (n) and p-values are reported in figure legends.

## Data availability

Raw and processed single-cell RNA-sequencing data generated in this study have been deposited in ArrayExpress under accession number E-MTAB-18078 and are accessible to reviewers via the following private link: https://www.ebi.ac.uk/biostudies/arrayexpress/studies/E-MTAB-18078?key=b279fb4f-639f-4f9b-9d71-6b8fcabd65e9. The public access link will be provided in the final version of the manuscript.

## ACKNOWLEDGMENTS

We express our gratitude to the study participants who volunteered for yellow fever vaccination, and to the clinical staff at Karolinska Institutet who conducted the vaccination trials and performed the sample collection, in particular Annika Olsson and Anna Färnet. We would like to acknowledge the MedH Flow Cytometry Core Facility (Karolinska Institutet), supported by KI/SLL, for providing cell sorting services and technical expertise. Single-cell library preparation and sequencing were performed by Xpress Genomics (Stockholm, Sweden). Computational resources were provided by the National Academic Infrastructure for Supercomputing in Sweden (NAISS), funded by the Swedish Research Council.

This research was supported by the following grants. S.Ad. was supported by the Swiss National Science Foundation (P500PB_211069, P5R5PB_230788, PZ00-3_232805). C.C. was supported by the Swedish Society for Medical Research (PG-22-0432-H-01). M.Bi. was supported by Swiss National Science Foundation (10.001.762), the German Research Foundation (SFB1648/1 2024–512741711) and the Mertelsmann Foundation. D.A.P. was supported by the Horizon Europe Framework Programme (101287766) and the PolyBio Research Foundation (Balvi B43). H.-G.L. was supported by the Swedish Research Council (2015-02499, 2020-01365), the Swedish Foundation for Strategic Research (SB12-0003), Region Stockholm (CIMED 2020-2022), and the Karolinska Institutet (HGL). M.Bu. was supported by the Swedish Research Council (2022-01313 and 2025-06596), the Knut and Alice Wallenberg Foundation (2021.0136), the Horizon Europe Framework Programme (ERC 101041484), the Swedish Society for Medical Research (CG-22 0009), the Swedish Cancer Society (22 2237 Pj and 25 4741 Pj), the Karolinska Institutet (2021-00513, 2022-01719, 2024-01271), the Åke Wibergs Stiftelse (M20-0190), the Center for Innovative Medicine (FoUI-988204), and the PolyBio Research Foundation (Balvi B43 and B90).

## AUTHOR CONTRIBUTIONS

Conceptualization: S.Ad. and M.Bu. Methodology: S.Ad., C.S., H.C., C.C., A.M., S.L.-L., and D.W. Software: S.Ad. and C.S. Validation: S.Ad., C.S., H.C., and C.C. Formal analysis: S.Ad. and C.S. Investigation: S.Ad., H.C., C.C., Y.G., A.M., D.W., A.E., B.B., and S.J.B. Resources: S.L.-L., S.Al., D.A.P., H.-G.L., M.Bi., and M.Bu. Data curation: S.Ad., C.S., and H.C. Writing— original draft: S.Ad. and M.Bu. Writing—review and editing: all authors. Visualization: S.Ad. and C.S. Supervision: S.Ad., M.Bi., D.A.P., H.-G.L., and M.Bu. Project administration: S.Ad. and M.Bu. Funding acquisition: S.Ad., M.Bi., D.A.P., H.-G.L., and M.Bu.

## FIGURE LEGENDS

**Extended Data Figure 1.**
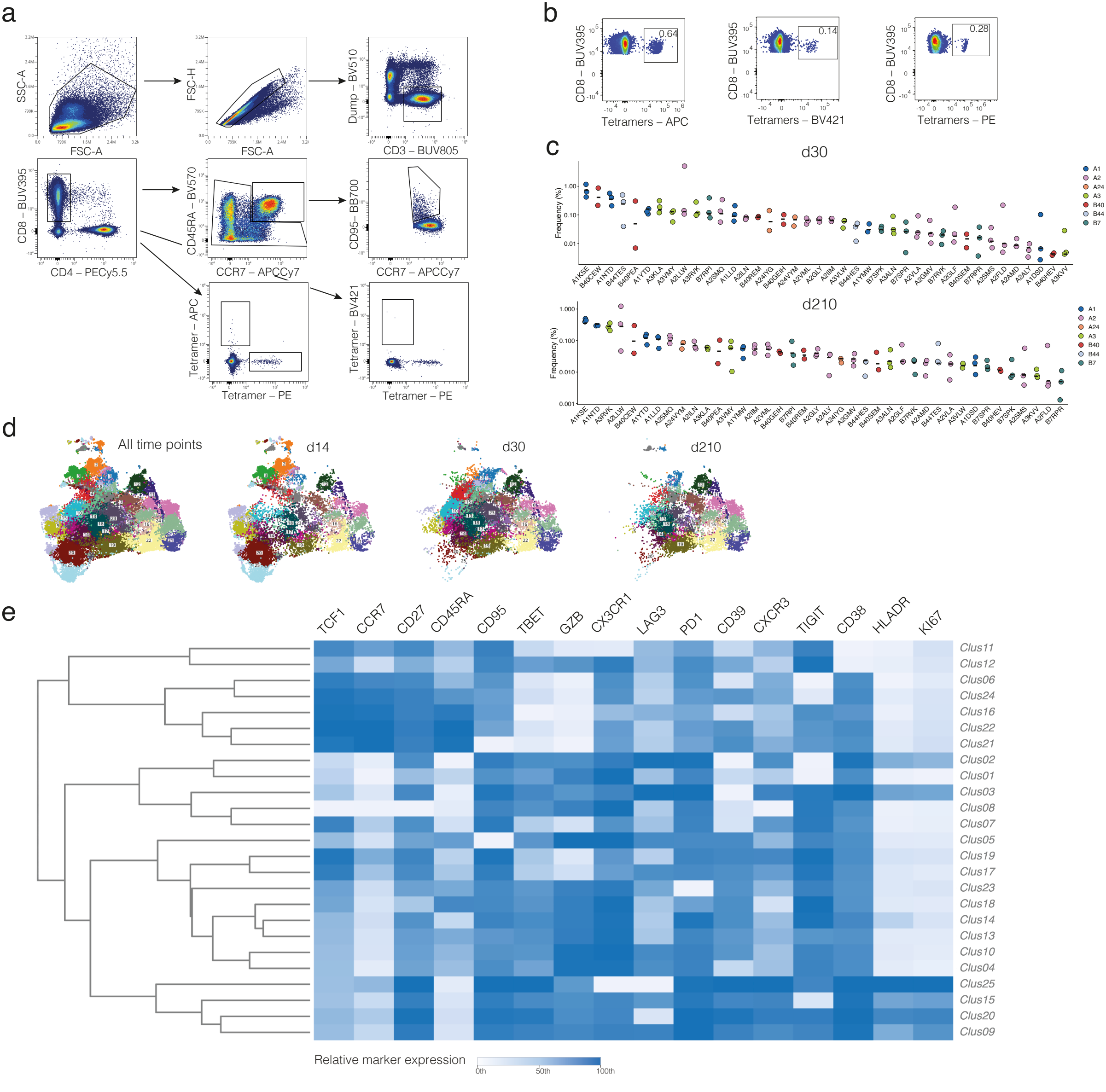
| Flow cytometry characterization of YFV-specific CD8^+^ T cell responses. **a,** Representative flow cytometry gating strategy for the identification of YFV-specific CD8^+^ T cells, including lymphocyte and singlet selection, CD3^+^ dump-negative cells, CD8^+^CD4^−^ T cells, CD45RA/CCR7 and CD95 gates, and identification of antigen-specific cells using pMHC-I tetramers. **b,** Representative identification of tetramer-positive CD8^+^ T cell populations using tetramers conjugated to different fluorochromes. Numbers indicate the frequencies of gated tetramer-positive cells. **c,** Frequencies of individual YFV-specific CD8^+^ T cell populations at d30 (upper panel) and d210 (lower panel), colored according to HLA class I restriction. **d,** UMAP representation of the 25 primary FlowSOM clusters across all time points and separately at d14, d30 and d210. **e,** Hierarchical clustering and heatmap of marker expression across the 25 FlowSOM clusters used to define the six phenotypic metaclusters.

**Extended Data Figure 2.**
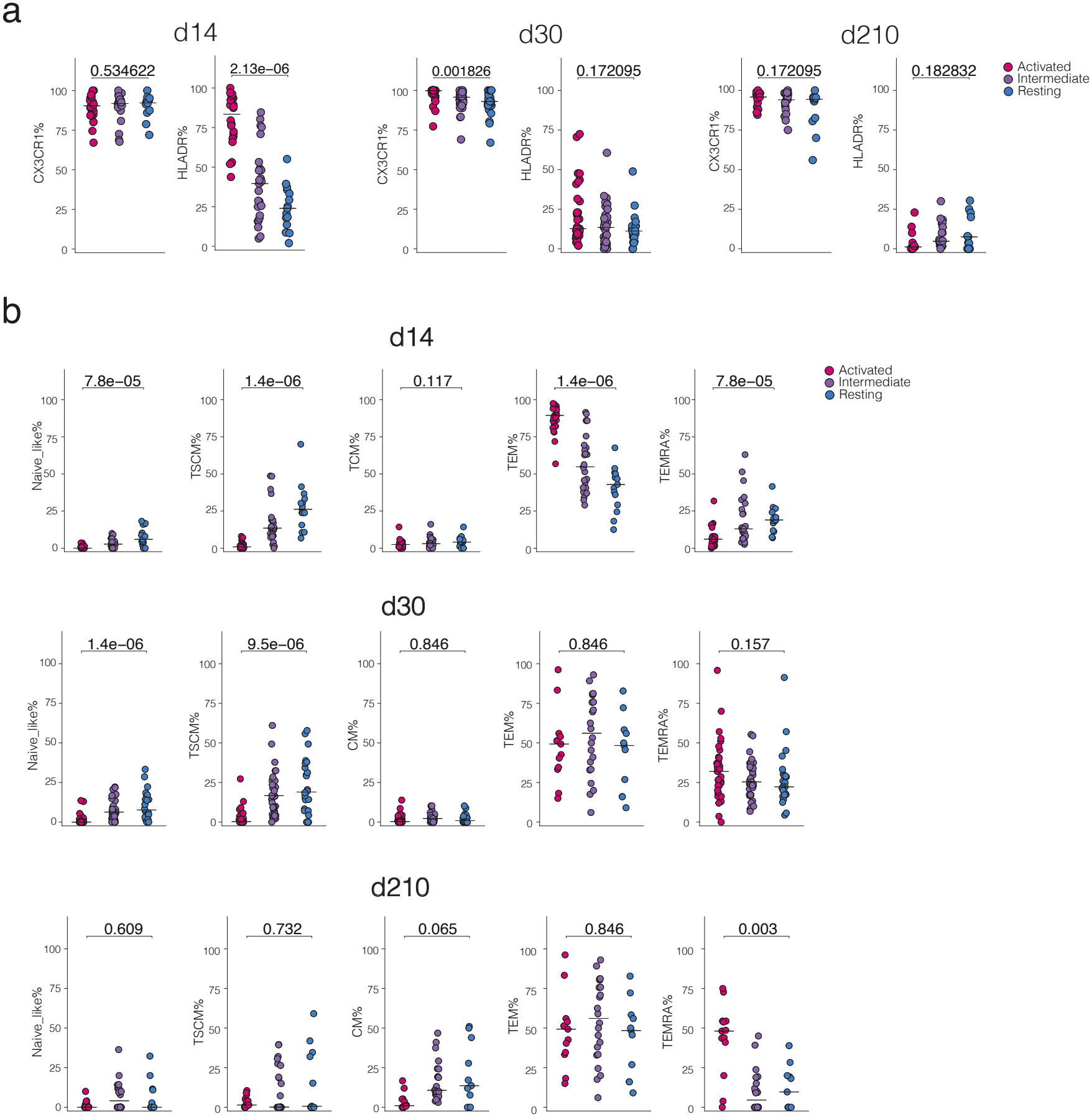
| Phenotypic differences between initially activated and resting YFV-specific CD8^+^ T cell populations. **a,** Frequencies of CX3CR1^+^ and HLA-DR^+^ cells in initially activated (iACT), intermediate and initially resting (iREST) populations at d14, d30 and d210. **b,** Frequencies of naive-like, TSCM, TCM, TEM and TEMRA subsets in iACT, intermediate and iREST populations at d14, d30 and d210. **a**–**b,** Each point represents an epitope-specific population from a single individual; horizontal bars indicate medians (populations with <20 parent events were excluded). P values were calculated using two-sided Wilcoxon rank-sum tests and adjusted using the Benjamini– Hochberg procedure.

**Extended Data Figure 3.**
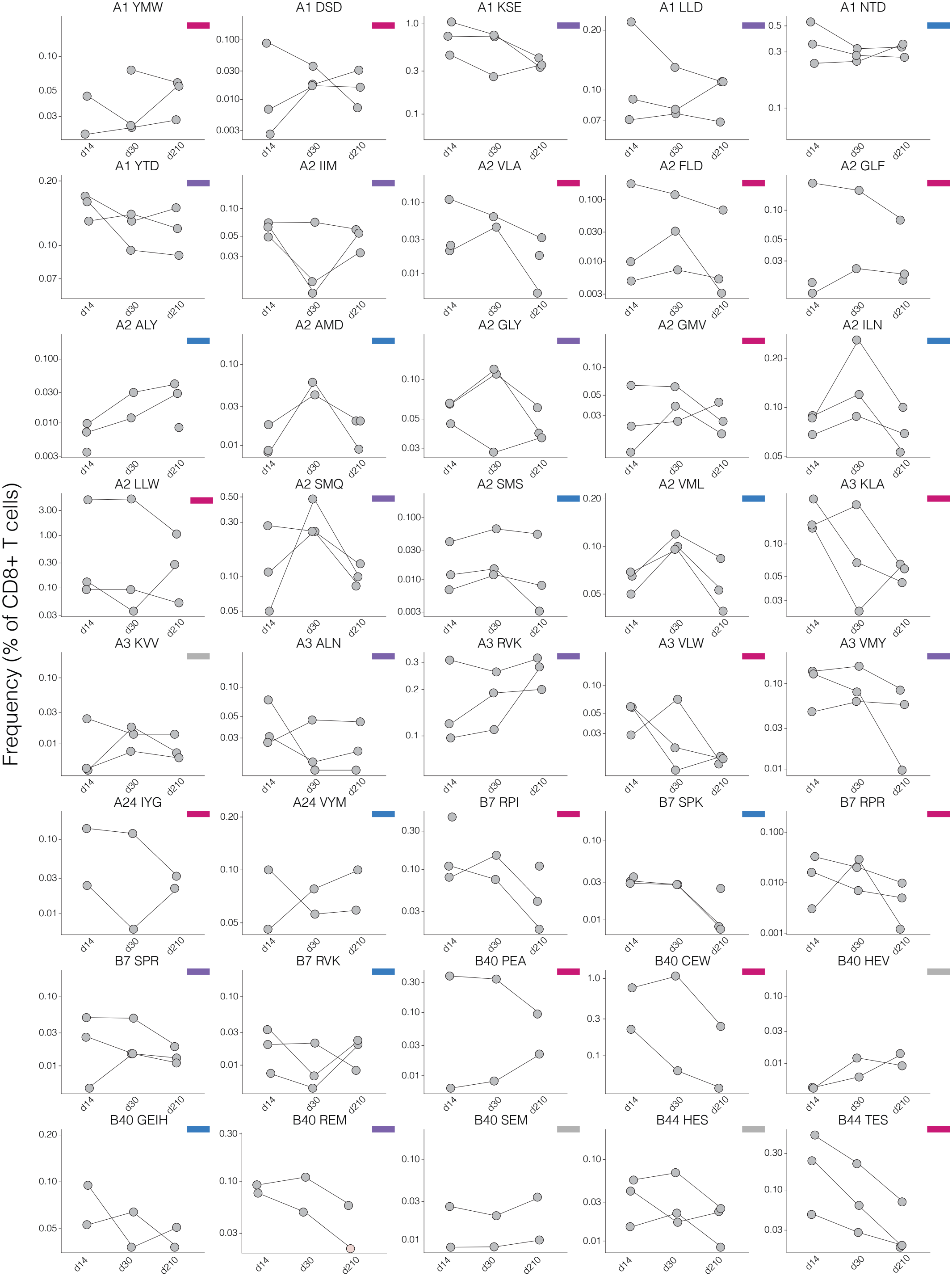
| Longitudinal dynamics of individual epitope-specific CD8^+^ T cell responses. **Frequencies** of individual YFV-specific CD8^+^ T cell populations at d14, d30 and d210. Each panel represents one epitope-specific response (n = 40, 4 epitopes were excluded due to lack of longitudinal sampling). Connected points indicate longitudinal measurements from the same donor. Colored bars indicate the initial differentiation-state classification of each response (iACT, intermediate, iREST or unclassified).

**Extended Data Figure 4.**
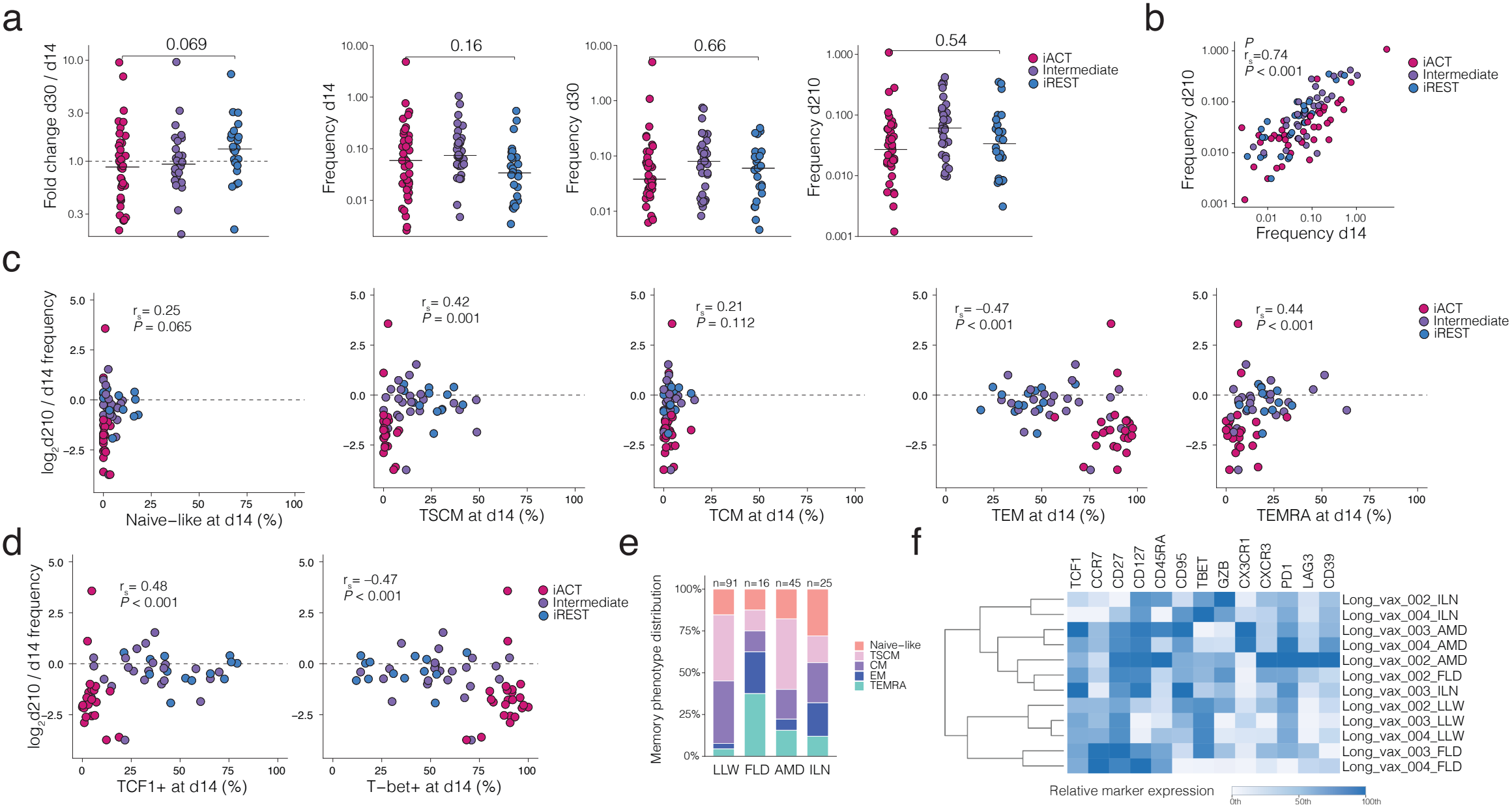
| Early phenotypic features are associated with persistence of YFV-specific CD8^+^ T cell populations. **a,** d30/d14 frequency ratio and frequencies of antigen-specific CD8⁺ T cells at d14, d30 and d210, expressed as percentages of total CD8⁺ T cells and grouped according to initial differentiation state (iACT, intermediate and iREST). Each point represents an epitope–donor observation, and horizontal bars indicate medians. The dashed line in the fold-change panel indicates no net change (ratio = 1). Comparisons between iACT and iREST populations were performed using two-sided Wilcoxon rank-sum tests. **b,** Correlation between antigen-specific CD8⁺ T cell frequencies at d14 and d210, expressed as percentages of total CD8⁺ T cells. Each point represents an epitope–donor observation, colored according to initial differentiation state. Spearman’s rank correlation coefficient (r_s_) and unadjusted P value are indicated. **c,** Correlations between the frequencies of naive-like, TSCM, TCM, TEM and TEMRA subsets at d14 and persistence (log₂ ratio of d210 to d14 antigen-specific frequencies). **d,** Correlations between the frequencies of TCF1^+^ and T-bet^+^ cells at d14 and persistence (log₂ ratio of d210 to d14 antigen-specific frequencies). **c**–**d,** Each point represents an epitope–donor observation, colored according to initial differentiation state. Populations with <20 parent events were excluded. Spearman’s rank correlation coefficients (r_s_) and Benjamini–Hochberg-adjusted P values are indicated, with correction across seven phenotypic features. **e,** Conventional memory-subset composition of LLW-, FLD-, AMD- and ILN-specific CD8^+^ T cell populations >10 years after vaccination. Proportions were calculated from pooled counts. Numbers above bars indicate the total number of phenotype-classified cells contributing to each distribution. **f,** Hierarchical clustering and heatmap of phenotypic marker expression in selected YFV-specific CD8^+^ T cell populations >10 years after vaccination. Clustering was performed using Euclidean distance and Ward linkage. Colors indicate relative marker expression, scaled independently for each marker (0th–100th percentile).

**Extended Data Figure 5.**
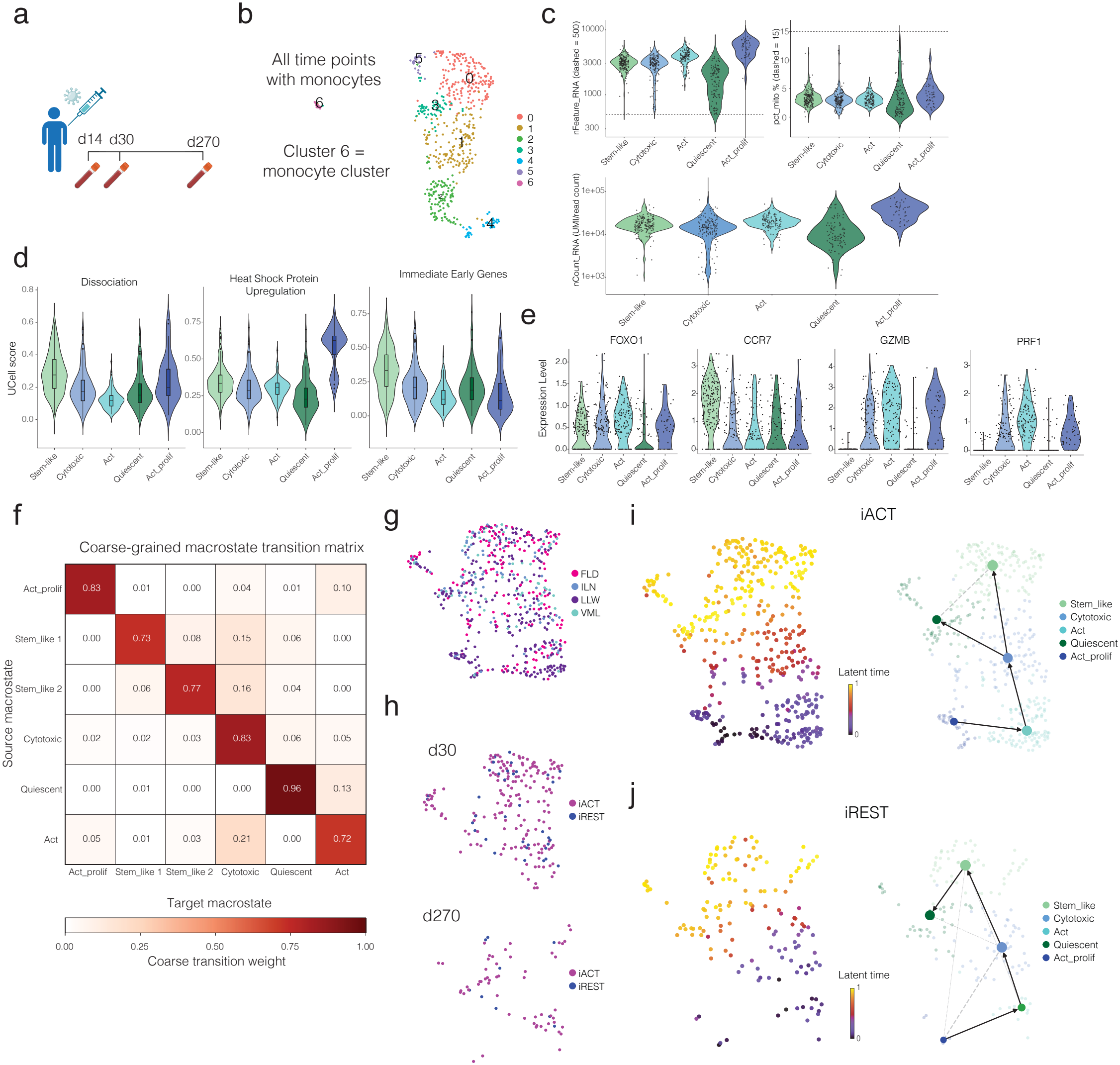
| Quality control and transcriptional trajectory analysis of YFV-specific CD8^+^ T cells. **a,** Schematic of the second longitudinal YFV vaccination cohort used for single-cell RNA sequencing, with sampling at d14, d30 and d270. **b,** UMAP visualization of YFV-specific CD8^+^ T cells before removal of the contaminating monocyte cluster (Cluster 6), colored by transcriptional cluster. **c,** Distribution of RNA-based quality-control metrics across the five retained transcriptional clusters, including the number of detected genes, mitochondrial RNA percentage and total RNA counts. Violin plots show the distributions of individual cells, with embedded boxplots indicating medians and interquartile ranges. Dashed lines indicate the QC thresholds of ≥500 detected genes and <15% mitochondrial UMI counts. **d,** Distribution of UCell scores for dissociation-associated, heat-shock protein and immediate-early gene signatures across the five transcriptional clusters (see methods for complete gene lists). Violin plots show the distributions of individual cells, with embedded boxplots indicating medians and interquartile ranges. **e,** Expression of representative stemness- and cytotoxicity-associated genes (FOXO1, CCR7, GZMB and PRF1) across the transcriptional clusters. **f,** CellRank-inferred coarse-grained transition matrix obtained using a VelocityKernel (weight 0.8) and a ConnectivityKernel (weight 0.2). Coarse-graining resolved six macrostates, distinguishing two macrostates within the stem-like transcriptional compartment. Rows and columns represent source and target macrostates, respectively. Color intensity indicates the magnitude of the inferred transition weights, with diagonal entries indicating self-transition weights. Negative transition weights arising from coarse-graining were set to zero for visualization. **g,** Distribution of LLW-, FLD-, ILN- and VML-specific CD8^+^ T cells pooled across d14, d30 and d270 within the transcriptional landscape, colored by epitope specificity. **h,** Distribution of iACT and iREST populations within the transcriptional landscape at d30 and d270. **i,** RNA velocity-derived latent time and PAGA-based connectivity between transcriptional states calculated for iACT populations. **j,** RNA velocity-derived latent time and PAGA-based connectivity between transcriptional states calculated for iREST populations.

**Extended Data Figure 6.**
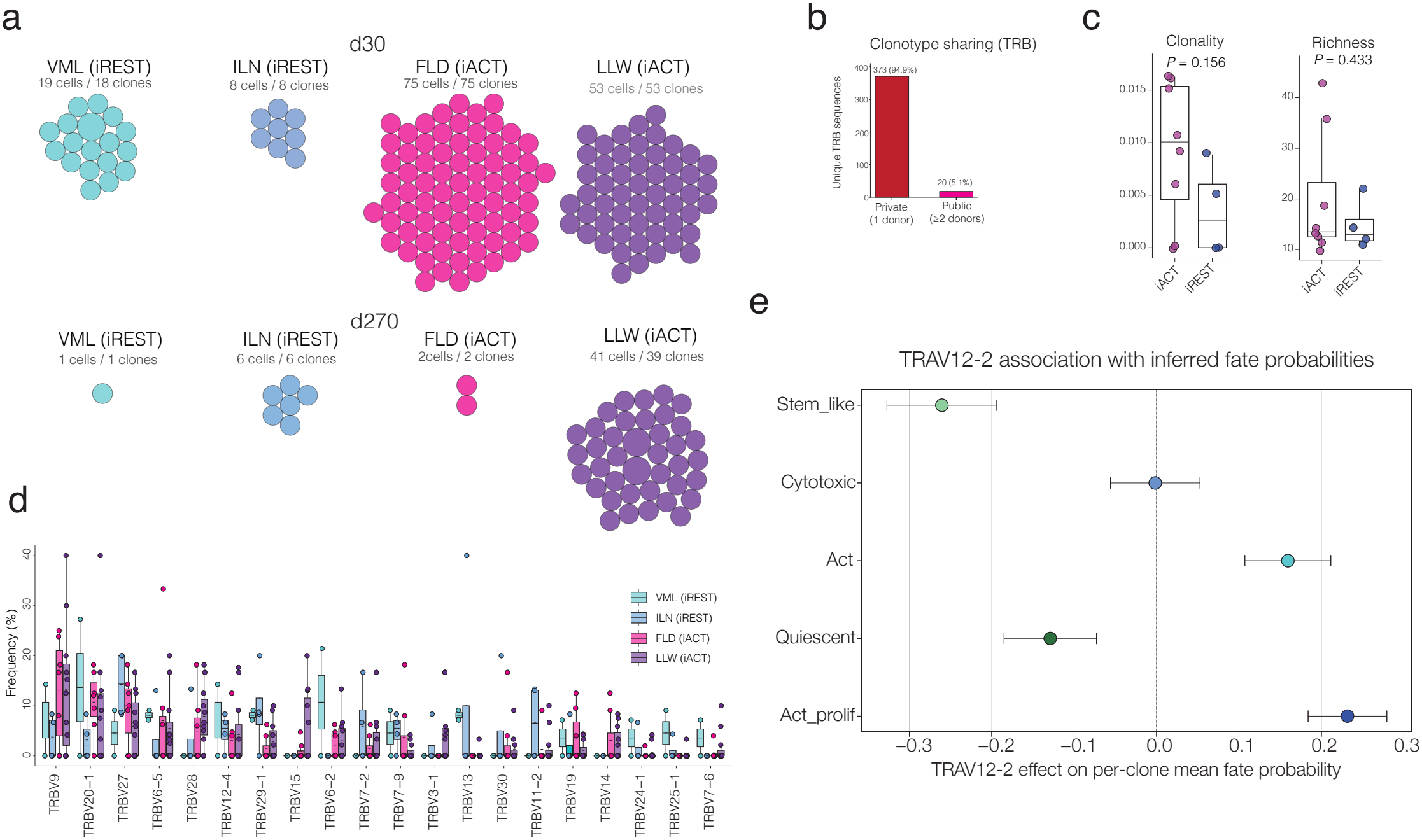
| TCR repertoire diversity and variable-gene usage in iACT and iREST populations. **a,** TCR clonotype composition of LLW-, FLD-, ILN- and VML-specific CD8^+^ T cell populations at d30 and d270. The numbers of recovered cells and distinct clonotypes are indicated. **b,** Distribution of private and public TRB clonotypes, defined by identical CDR3β amino acid sequences detected in one donor or at least two independent donors, respectively. Pooled data from d14, d30, and d270. **c,** Comparison of TCR clonality and richness between iACT and iREST populations at d14. Richness was defined as the number of unique productive TRB clonotypes per repertoire, and clonality as 1-Pielou’s evenness (Shannon diversity divided by its theoretical maximum). Each point represents an epitope-specific repertoire from an individual donor. Boxplots indicate medians and interquartile ranges. Clonality and richness differences were tested with a linear mixed-effects model (metric ∼ group + (1|donor); lmerTest v3.1) to account for the same donors contributing samples to both groups. P values are indicated. **d,** Frequencies of selected TCR β-chain variable (TRBV) genes across LLW-, FLD-, ILN- and VML-specific populations. Colors indicate epitope specificity. Error bars indicate interquartile ranges. **e,** Association between TRAV12-2 usage and CellRank-inferred fate probabilities across the five transcriptional states. Effect estimates were obtained from linear mixed-effects models comparing clone-level mean fate probabilities between TRAV12-2-expressing and other clonotypes, with donor as a random effect. Dots indicate estimated effects and error bars indicate Wald 95% confidence intervals. Positive and negative values indicate higher and lower inferred fate probabilities, respectively, associated with TRAV12-2 usage. The dashed vertical line indicates no effect.

**Extended Data Figure 7.**
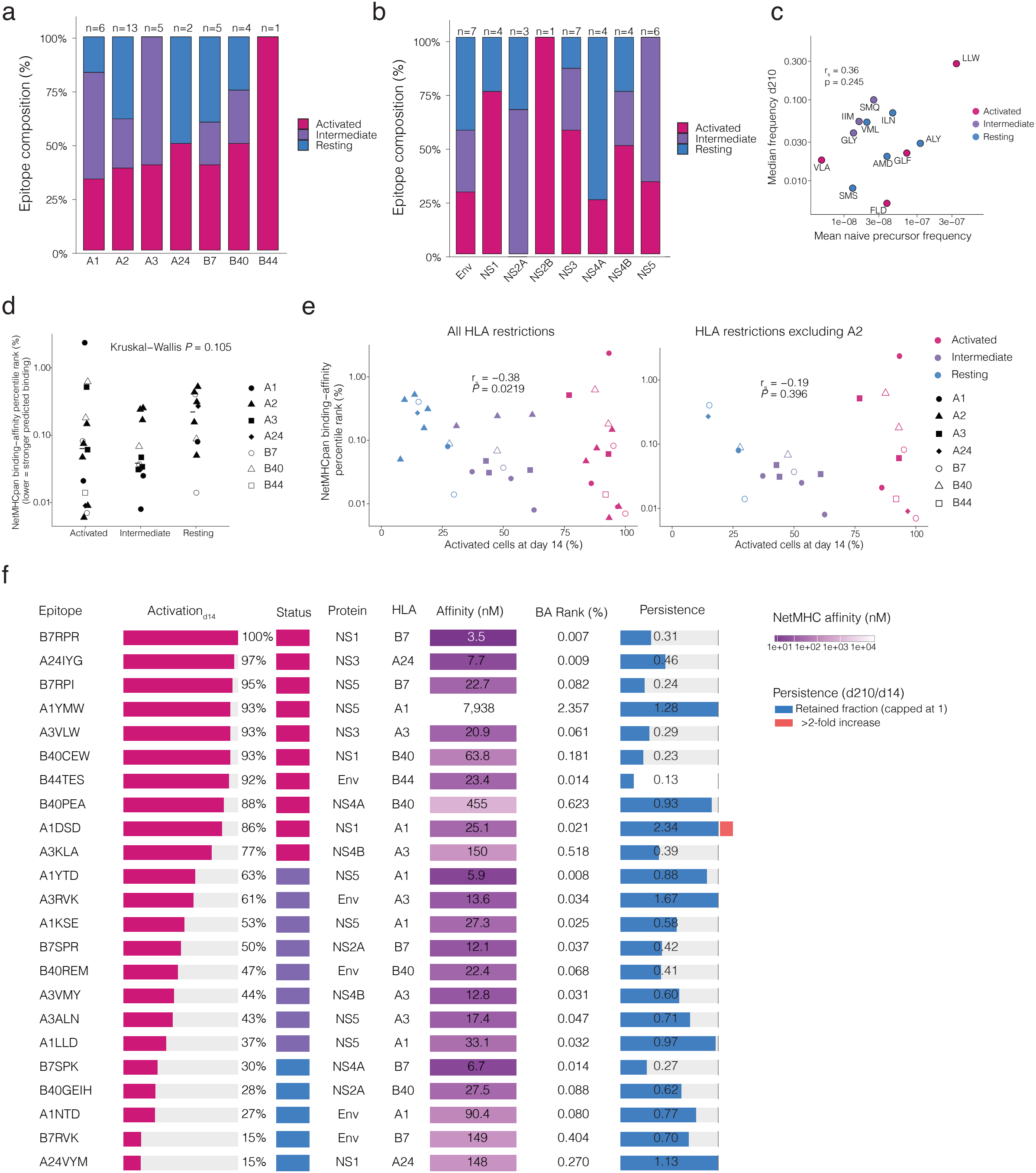
| Epitope characteristics and predicted peptide–HLA binding in relation to early differentiation. **a,** Distribution of epitope-specific iACT, intermediate or iREST populations across the seven HLA class I restrictions, excluding unclassified responses. The number of classified epitopes is shown above each bar. **b,** Distribution of epitope-specific iACT, intermediate or iREST populations across eight YFV protein-of-origin categories, excluding unclassified responses. The number of classified epitopes is shown above each bar. **c,** Correlation between mean naive precursor frequency measured in YFV-unexposed donors and median antigen-specific CD8^+^ T cell frequency at d210 across HLA-A*02:01-restricted epitopes. Each point represents an individual epitope, colored according to initial differentiation state. Spearman’s rank correlation coefficient and P value are indicated. **d,** NetMHCpan-predicted binding-affinity (BA) percentile ranks across iACT, intermediate and iREST groups, including all HLA restrictions. Each point represents an individual epitope, with symbol shape indicating HLA restriction. Horizontal bars indicate medians. Differences between differentiation-state groups were assessed using a Kruskal–Wallis test. **e,** Association between the proportion of activated cells at d14 and BA percentile rank across all 36 classified epitopes (left) and after exclusion of the 13 HLA-A*02:01-restricted epitopes (right). Spearman’s rank correlation coefficients (r) and corresponding P values are shown. **f,** Integrated overview of additional classified epitope-specific responses not displayed in Fig. 4g, showing the proportion of activated cells at d14, initial differentiation-state classification, YFV protein of origin, HLA restriction, NetMHCpan-predicted peptide–HLA binding affinity (IC₅₀, nM), BA percentile rank, and persistence expressed as the d210/d14 frequency ratio. Responses are ordered by decreasing proportion of activated cells at d14. Persistence was calculated for each epitope as the back-transformed median log₂(d210/d14) frequency ratio across donors with matched measurements. Blue bars represent the retained fraction, capped at 1 for visualization, with numerical labels indicating the actual ratios. Red markers indicate ratios greater than 2, corresponding to a more than twofold increase in frequency between d14 and d210.

